# Aging Enhances Oculo-Neural Coupling During Speech Processing Under Competing Speech

**DOI:** 10.64898/2026.12.10.772887

**Authors:** Veronika Holler, Annika Etzler, Karolina Ignatiadis, Fabian Schmidt, Thomas Hartmann, Anne Hauswald, Hsu-Wen Huang, Quirin Gehmacher, Nathan Weisz

## Abstract

Aging affects auditory processing and speech comprehension, particularly under challenging listening conditions. Recent evidence has highlighted the role of temporally aligned eye movements during speech processing (Ocular Speech Tracking), as well as their involvement in neural processing of speech (Oculo-Neural Coupling). However, the functional relevance of both processes remains unclear. Investigating how these mechanisms change with an aging auditory system provides an opportunity to gain insight into potential adaptive properties. We expect individuals experiencing age-related difficulties in speech processing to rely more on Ocular Speech Tracking and Oculo-Neural Coupling, assuming that these serve as a supportive function. Here we demonstrate that Oculo-Neural Coupling and Ocular Speech Tracking increase in the presence of a competing second speaker. For Oculo-Neural Coupling, this was particularly enhanced in older adults. This effect was further related to better speech comprehension and individuals with greater hearing loss relied more on Oculo-Neural Coupling. These findings establish the oculomotor system as a compensatory contributor to speech processing, offering new insights into how the aging auditory system adapts to challenging listening conditions.

## 1 Introduction

Age-related changes in sensory systems can alter both the quality and availability of incoming information and, consequently, the neural mechanisms involved in its continuous processing (Bergman et al., 2021; Correia et al., 2016). The auditory system is particularly affected, given the high prevalence of age-related hearing loss and the well-documented changes in neural pathways (Peelle and Wingfield, 2016; Peelle et al., 2011; Slade et al., 2020). Within the auditory domain, speech processing is of particular importance because it forms the foundation of human communication and social participation. At the same time, it is especially vulnerable to aging, due to its complex and dynamic nature, requiring the integration of information across multiple sensory modalities and temporal scales (Brooks et al., 2018; Hickok and Poeppel, 2007; Rimmele, Sussman, and Poeppel, 2015). Because speech unfolds continuously over time, successful processing depends on the brain’s ability to organize and segment incoming information into meaningful units. These units include several features, on a linguistic and acoustic level, all shown to be parsed and represented separately in the brain (Schmidt et al., 2023; Teng et al., 2019). However, age-related changes in the temporal resolution and structure of auditory processing have been shown to affect the perception and comprehension of spoken language beyond hearing loss (Babkoff and Fostick, 2017; Bidelman et al., 2014; Huang et al., 2012). These effects become particularly apparent in challenging listening scenarios, where attending and segregating speech streams place increased demands on auditory processing, often resulting in greater difficulties for older adults (Füllgrabe et al., 2015). In this context, an important question is how closely the brain tracks continuously unfolding speech. Neural Speech Tracking provides a means of addressing this question by quantifying the correspondence between neural activity and the temporal and spectral dynamics of speech (Ding and Simon, 2012; Doelling et al., 2014; Lalor and Foxe, 2010; Schmidt et al., 2023). An alignment of neural activity and speech dynamics can be observed for slow amplitude modulations as represented in the speech envelope, but also extends to higher-level linguistic properties, pitch, and fine temporal structure (Ding et al., 2016; Schmidt et al., 2023; Teng et al., 2019). As such, it offers a promising framework for investigating how age-related changes in hearing and neural processing shape speech perception. Notably, Neural Speech Tracking is modulated by the listeners’ attention, suggesting a potential role in the difficulties during speech stream segregation that older adults experience in challenging listening environments (Rimmele, Zion Golumbic, et al., 2015). A recent review of Ratelle and Tremblay (2025) on Neural Speech Tracking in relation to aging, hearing loss, and challenging listening situations highlighted that aging, even in the absence of clinically present hearing loss, affects tracking mechanisms: an increase in age robustly went along with enhanced Neural Speech Tracking of both attended and unattended speech streams. Several studies further suggest that age-related hearing impairment and declines in attentional control interactively contribute to this observed enhancement (Decruy et al., 2019; Moore et al., 2014; Petersen et al., 2017). Whether this age-related increase in Neural Speech Tracking is of behavioral significance remains debated. Prominent interpretations highlight age-related neural decline rather than an adaptive reason behind enhanced Neural Speech Tracking in older individuals. The observed enhancement may reflect a more general reduction of neural inhibition, a phenomenon frequently reported in the aging auditory cortex (Herrmann, 2023, 2025). Another reason could be the reduced connectivity between speech processing networks and consequently, a more redundant and inefficient processing (Karunathilake et al., 2023; Peelle et al., 2010; Presacco et al., 2016a; Zan et al., 2020). In contrast to this perspective, there is also evidence suggesting that the increased involvement of brain regions like the frontal lobe is the result of a mechanism compensating for the effortful listening older adults experience (Kuchinsky and Vaden, 2020; Pichora-Fuller et al., 2016) or even an adaptive compensation process for general cognitive decline (Park and Reuter-Lorenz, 2009; Reuter-Lorenz and Park, 2014). Taken together, these findings suggest that age-related alterations in speech processing arise not only from changes in the quality of sensory input, but also from alterations in the mechanisms that support the temporal organization of continuous speech processing.

Research on Neural Speech Tracking demonstrates that listening to speech is not a passive process. Extending this perspective, a growing body of literature has identified a systematic involvement of the oculomotor system during auditory speech perception, showing that saccadic eye movements and blinking behavior align temporally with auditory stimuli (Holtze et al., 2023; Huviyetli and Chait, 2026; Jin et al., 2018; LaCroix and Ratiu, 2025; Rizzuto et al., 2026). Specifically, our recent work on oculomotor contributions to auditory processing demonstrates that, much like neural activity, eye movements are systematically coupled to the temporal structure of speech, as measured by features such as the speech envelope (Benz et al., 2025; Gehmacher et al., 2024; Schubert et al., 2026). This phenomenon, termed Ocular Speech Tracking, emerges also in the complete absence of speech-related visual input. Ocular Speech Tracking has been observed in single and dual speaker paradigms and is modulated by selective attention, exhibiting stronger tracking of attended than unattended speech streams (Gehmacher et al., 2024; Schubert et al., 2025). The strength of Ocular Speech Tracking has also been associated with sentence intelligibility, further supporting its functional relevance for speech perception (Gehmacher et al., 2024; Schubert et al., 2026). A key question regarding the interpretation of these findings is whether eye movements merely accompany speech processing or whether they actively contribute to it. The aforementioned studies provide further insights into the role of Ocular Speech Tracking by linking it to Neural Speech Tracking (Gehmacher et al., 2024; Schubert et al., 2026). Across both studies, the relationship between speech and neural activity was significantly mediated by vertical and horizontal eye movements, respectively. These effects were observed in temporal and parietal regions in both hemispheres, emphasizing the involvement of auditory and attentional networks. Such findings are consistent with evidence that oculomotor activity can modulate excitability in the auditory cortex (O’Connell et al., 2020). In line with the proposed mechanism in Gehmacher et al. (2024), we follow up on the idea that the oculomotor system may contribute to speech perception by modulating auditory cortical activity at behaviorally relevant moments, i.e., while attending to speech. This modulation may support the temporal organization of continuously unfolding auditory input, thereby supporting speech processing.

Consequently, we hypothesize that the oculomotor system indeed serves a supportive role in speech processing. We frame this hypothesis within the concept of active motor parsing, whereby the brain uses motor activity to guide and facilitate perception (cf. Schroeder et al., 2010). Typically, active sampling frameworks, e. g. in the visual domain, describe a direct link between the motor act (e.g., eye movements) and orientation of the sensory receptor (e.g., the eye), to enhance sampling of the sensory (e.g., visual) input. Extending this framework to an oculomotor involvement in purely auditory speech processing, this link is less direct. However, the combination of evidence on Ocular and Neural Tracking of speech and the relationship between those two systems suggests that eye movements participate in an active sampling process. This could be reflected in both, an enhanced Ocular Speech Tracking, or an increase in coupling between eye movements and neural processing. These contributions of eye movements may then become increasingly important as listening becomes more challenging, whether due to aging or a distracting second speaker.

Here, we therefore examine whether Ocular Speech Tracking and the coupling between speech-related eye movements and brain activity differ between younger and older adults and whether these mechanisms relate to behavioral measures. We refer to the relationship between eye movements and neural activity as Oculo-Neural Coupling, defined as the additional variance eye movements explain in the brain during speech processing beyond what is already captured by Neural Speech Tracking of the acoustic envelope. To do so, we simultaneously recorded magnetoencephalography (MEG) and eye tracking data while younger and older adults listened to excerpts of natural speech, either in isolation or in the presence of a competing speaker. Using Temporal Response Functions (TRFs), we replicated findings on attentional modulation of Ocular Speech Tracking (Gehmacher et al., 2024). In contrast to Neural Speech Tracking, Ocular Speech Tracking only showed a weak but not significant age difference. However, consistent with our central hypothesis, Oculo-Neural Coupling was stronger in older adults, particularly in the dual speaker scenario. This effect was related to improved speech comprehension, suggesting behavioral relevance of this mechanism. Together, these findings suggest that older adults increasingly recruit the oculomotor system to support speech processing when listening becomes challenging.

## 2 Results

In this study, 110 participants from two age groups (younger and older adults) listened to audiobooks presented in either a single or dual speaker scenario (Figure 1). We recorded MEG and eye tracking data and asked participants to rate speech comprehension and task effort. Pure Tone Audiometry (PTA) scores were assessed for a subset of participants. We calculated TRFs to establish the relationship between the heard speech envelope and ocular or neural activity, thus quantifying Ocular Speech Tracking and Neural Speech Tracking, respectively. In order to assess how well eye movements predict neural activity beyond the information provided by the speech envelope, we used eye movements as an additional predictor alongside the speech envelope, with neural activity as the response. We then subtracted the prediction accuracies of the Neural Speech Tracking model from those of the combined model (for an overview over the TRF models see (Figure 2) resulting in our measure for Oculo-Neural Coupling. Using Bayesian regression models, we examined the relationships between the behavioral variables (PTA, speech comprehension, and task effort) and our three measures of speech processing: Ocular Speech Tracking, Neural Speech Tracking, and Oculo-Neural Coupling.

**Figure 1:**
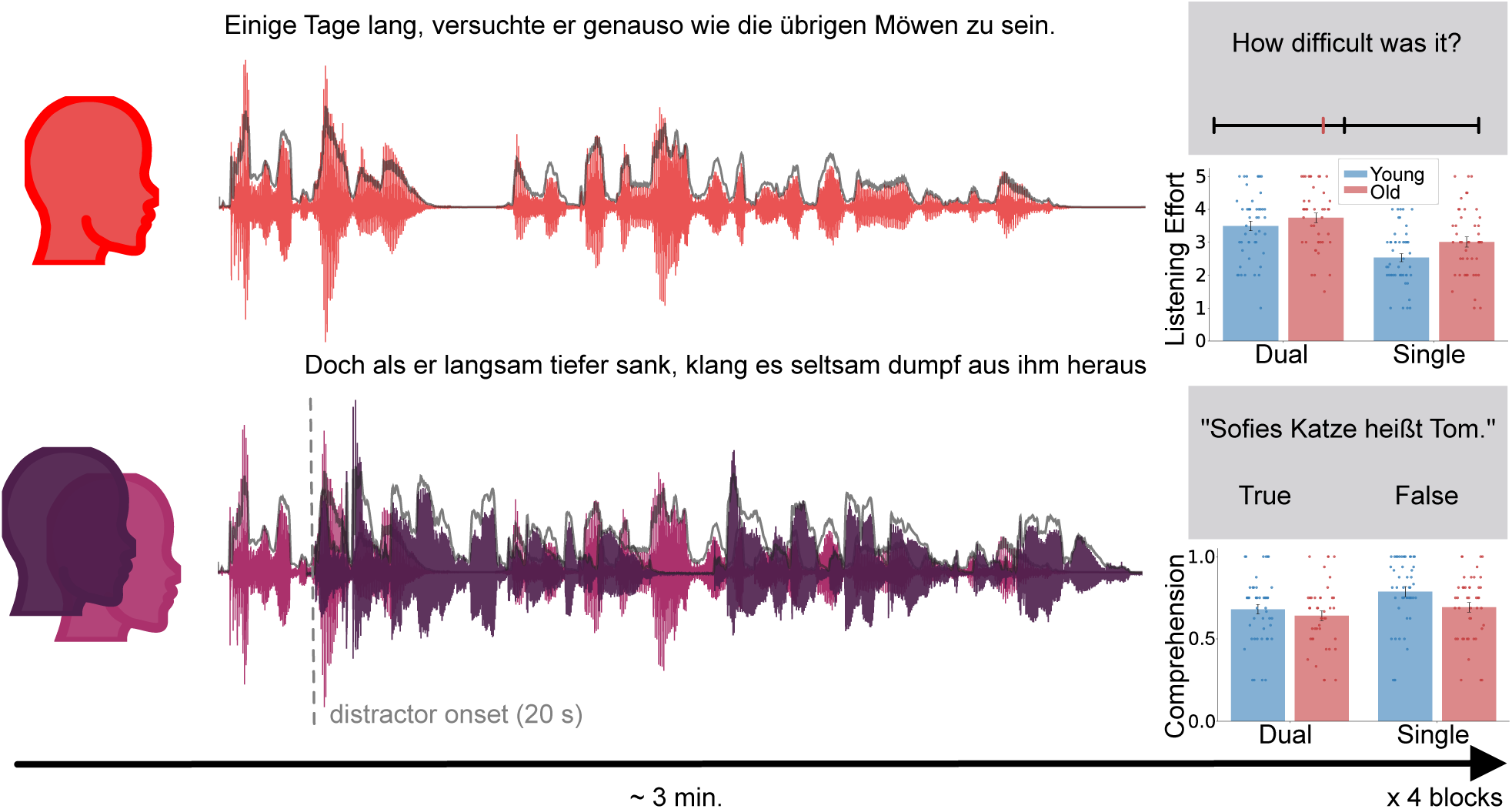
Experimental paradigm for assessing attention-related ocular and neural speech processing. Participants listened to single speaker (upper panel) or dual speaker (lower panel) audio files while looking at a fixation cross at the centre of a grey screen and MEG and eye tracking data were recorded. In dual speaker trials, distractor speaker onset was 20 s after target speaker and participants were instructed to attend to the first speaker. Trials lasted approximately three minutes. At the end of each trial, participants were asked to rate the perceived task effort on a five-point Likert scale on task difficulty. In addition, speech comprehension was assessed with a True vs. False statement at the end of each trial. Each of four recording block consisted of one single speaker trial and one dual speaker trial. Descriptive statistics of the task effort as well as speech comprehension outcome are depicted in the bar charts on the right figure edge.

**Figure 2:**
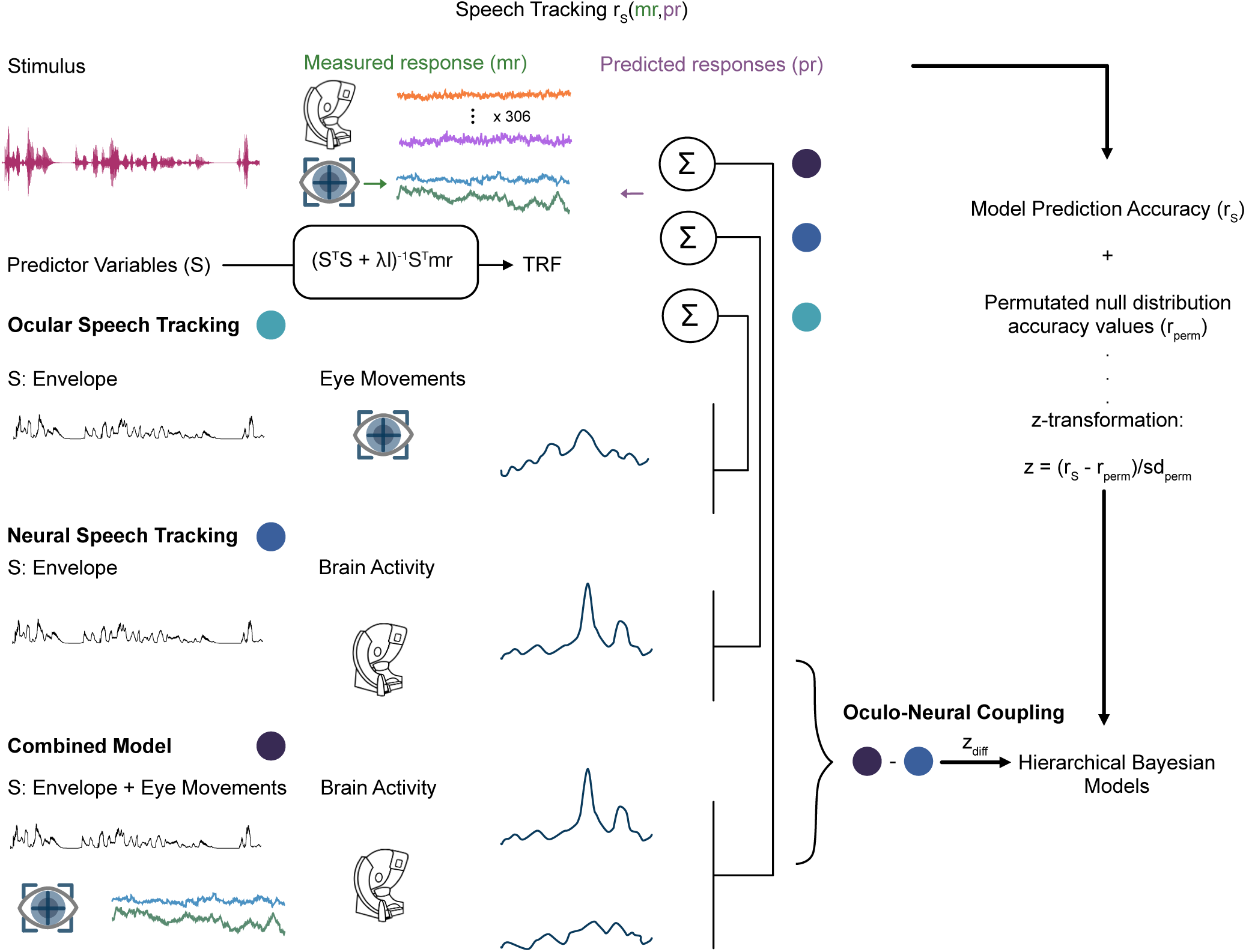
Quantification for attention-related ocular and neural speech processing. Speech tracking was operationalized using TRFs, which can be used to predict a measured response (eye movements or brain activity) with different audio-derived feature variables (S) at multiple time lags. The predicted response is then correlated with the measured response, resulting in model prediction accuracy values, which we z standardized against a permuted of accuracy values representing the distribution under the assumption of a null effect (see supplementary information, Figure S6). Those standardized accuracy values were entered into hierarchical Bayesian models (cf. Schmidt, Demarchi, et al., 2026) as dependent variables to further investigate age and attention related differences. In sum, three TRF models were computed: one for investigating Ocular Speech Tracking, one for Neural Speech Tracking and a combined model with the speech envelope and eye movements predicting brain activity. For the latter, we subtracted prediction accuracy values of the Neural Speech Tracking model, resulting in prediction accuracy values for Oculo-Neural Coupling beyond the speech envelope.

### 2.1 Ocular Speech Tracking is present across age groups

We aimed to replicate previous findings on Ocular Speech Tracking and to determine whether these tracking mechanisms are preserved or enhanced with age. To address this question, we fitted models predicting eye movements from the speech envelope and evaluated their posterior distributions against zero across speaker scenarios and age groups (Figure 3a).

**Figure 3:**
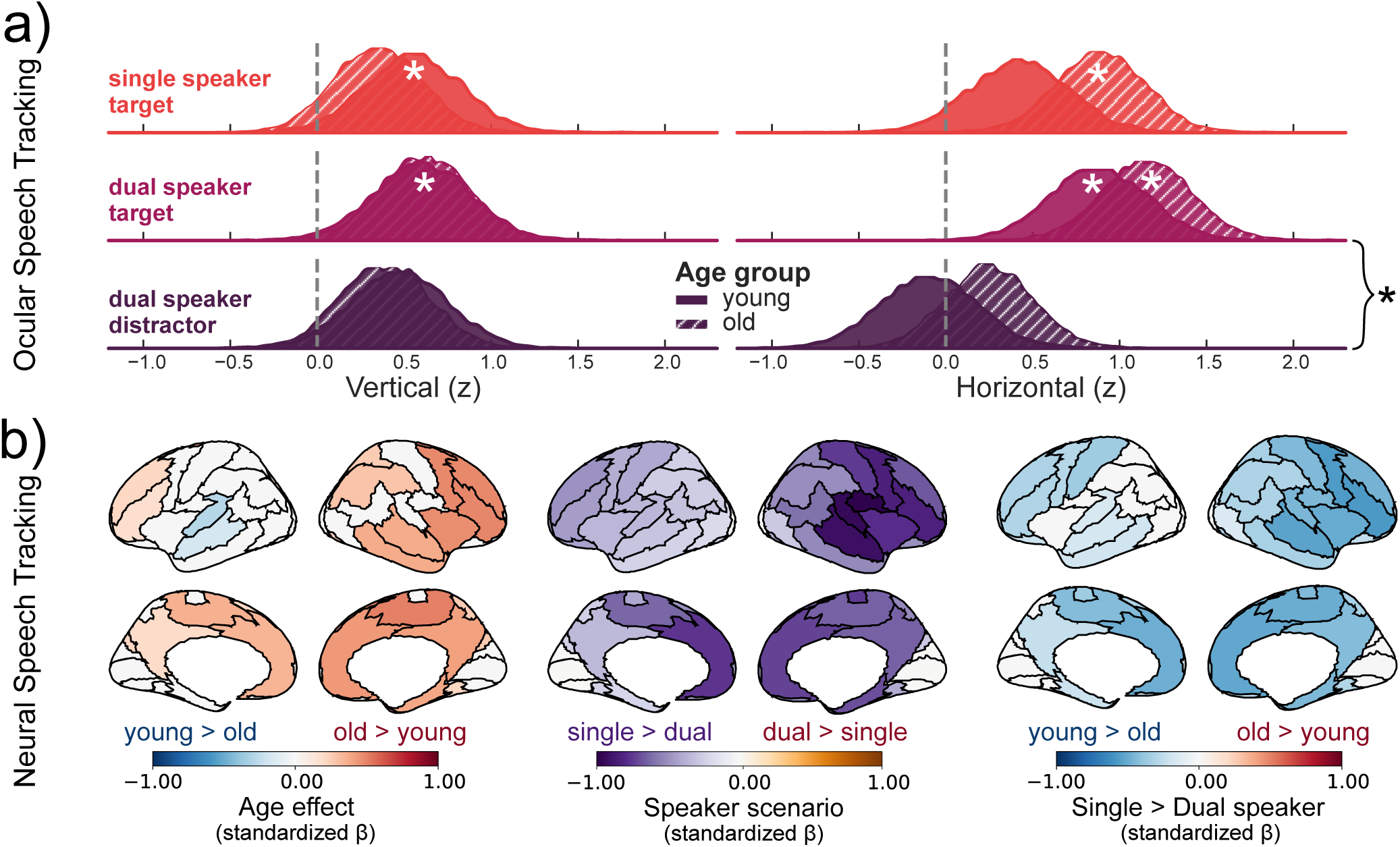
Ocular and Neural Speech Tracking by age group and speaker scenario. Statistics were obtained using Bayesian hierarchical models based on TRF model prediction accuracies. **a)** Ocular Speech Tracking. Significant tracking is highlighted with an asterisk within posterior distributions and defined as the respective 94%HDI interval not containing zero. Vertical and horizontal eye movements significantly tracked the attended speaker in a dual speaker scenario in both age groups. Older adults significantly tracked the single speaker in horizontal eye movements, whereas younger adults significantly tracked the single speaker in vertical eye movements. **b)** Neural Speech Tracking of the envelope. Colored cortex areas represent the mean posterior value for each area. White regions represent non-significant cortex areas where the posterior distribution overlapped with the region of practical equivalence. Left panel: Neural Speech Tracking as a function of age. Older participants exhibit stronger Neural Speech Tracking widespread across the cortex, whereas younger subjects show increased Neural Speech Tracking in the auditory cortex. Middle panel: Neural Speech Tracking as a function of speaker scenario. The target speaker is being tracked stronger for the single speaker scenario. Right panel: Neural Speech Tracking differences between speaker scenarios as a function of age. Younger participants show a larger difference between tracking strengths between speaker scenarios.

Vertical eye movements tracked the target speaker in the dual speaker scenario in both younger (*β*=0.61, 94% HDI=[0.08, 1.13]) and older adults (*β*=0.62, 94% HDI=[0.15, 1.10]). In contrast, neither of the age groups significantly tracked the distractor speaker (younger adults: *β*=0.47, 94% HDI=[-0.04, 1.01]; older adults: *β*=0.39, 94% HDI=[-0.06, 0.89]). Only younger adults significantly tracked single speaker trials ( *β*=0.55, 94% HDI=[0.04, 1.08]); older adults did not (*β*=0.35, 94% HDI=[-0.13, 0.80]). Post-hoc tests revealed neither significant age differences in any of the speaker scenarios, nor differences in speaker scenarios within each age group.

In horizontal eye movements, comparisons against zero revealed a pattern that was overall similar to that shown in vertical eye movements, with a more pronounced attentional effect and a trend towards stronger tracking within older adults. The target speaker in dual speaker scenarios was significantly tracked in both younger (*β*=0.88, 94% HDI=[0.36, 1.41]) and older adults (*β*=1.16, 94% HDI=[0.68, 1.65]). The dual speaker distractor trials were tracked by neither the younger (*β*=-0.10, 94% HDI=[-0.62, 0.44]) nor the older adults (*β*=0.25, 94% HDI=[-0.22, 0.72]). In contrast to vertical eye movements, only older adults significantly tracked single speaker trials (*β*=0.89, 94% HDI=[0.42, 1.37]); younger adults did not (*β*=0.42, 94% HDI=[-0.10, 0.96]). Again, there were no significant age differences within each of the speaker scenarios. However, in contrast to vertical eye movements, post-hoc tests, comparing speaker scenarios within each age group, showed significant enhanced tracking in dual speaker target compared to dual speaker distractor trials in both younger adults (*β*=-0.98, 94% HDI=[-1.66, -0.21]) and older adults (*β*=-0.91, 94% HDI=[-1.58, -0.27]).

Overall, we replicated the attention dependence of Ocular Speech Tracking and extended these findings to an older population. We did not observe significant global differences in Ocular Speech Tracking between the two age groups according to our significance criteria. Nevertheless, *β*-coefficients in older adults were larger across all speaker scenarios, particularly for horizontal eye movements. Although these differences did not reach statistical significance, they leave open the possibility that Ocular Speech Tracking may be more pronounced in older adults. Furthermore, the stronger differential tracking of target versus distractor speaker in horizontal compared to vertical eye movements in the dual speaker scenario suggests a pronounced role of horizontal eye movements in speech-stream segregation.

### 2.2 Neural Speech Tracking is modulated by age

We examined Neural Speech tracking to establish that its modulation with attention and age was in line with the existing literature, but also to derive a first measure for the temporal organization of speech input in the brain before considering eye movements. Therefore, we estimated a TRF model with the speech envelope as the predictor and the source reconstructed MEG data as the response. The main effect of age showed widespread stronger prediction accuracies for the older group in frontal, temporal and parietal cortex areas (*β*=0.34; range between cortex areas [0.17, 0.50]), dominantly in the right hemisphere. Younger participants exhibited stronger tracking in the left temporal lobe, namely in early auditory and auditory association areas (*β*=-0.23; range between cortex areas [-0.28, -0.18]) (Figure 3b, left panel). For the main effect of speaker scenario, prediction accuracy was higher for the single speaker than for the dual speaker scenario across widespread cortical regions (*β*=-0.50; range between cortex areas [-0.99, -0.19]) (Figure 3b), middle panel). The interaction between speaker scenario and age group revealed a more pronounced increase in prediction accuracies in the single speaker relative to the dual speaker in younger than in older participants across parietal and frontal cortex areas (*β*=-0.36; range between cortex areas [-0.58, -0.16]) (Figure 3b, right panel).

### 2.3 Oculo-Neural Coupling is pronounced in older participants

We further addressed whether eye movements contribute to neural activity beyond the variance that is already explained by the acoustic envelope, thereby distinguishing the mechanism from Neural or Ocular Speech Tracking. For this purpose we used the difference in prediction accuracy between the combined model (”eye movements and speech envelope predicts brain activity”) and the Neural Speech Tracking model (”speech envelope predicts brain activity”) (Figure 2) as a dependent variable. The older age group showed a larger increase in prediction accuracy by adding eye movements as a predictor (*β*=0.19; range between cortex areas [0.12, 0.24]). This was observable mostly in the parietal and temporal lobe of the left hemisphere (Figure 4a), including parts of the insular and inferior frontal lobe, auditory association areas, inferior parietal lobe and medial/lateral temporal lobe. For the effect of speaker scenario, eye movements increased prediction accuracies for the dual speaker scenario in the right and left frontal lobe (*β*=0.15; range between cortex areas [0.12, 0.19]), covering the dorsolateral prefrontal and inferior frontal lobe. The interaction between age group and speaker scenario showed a mixed pattern. For the older subjects, eye movements predicted a stronger difference between speaker scenarios in auditory association areas and medial temporal lobe of the left hemisphere, as well as premotor areas and the cingulate and medial prefrontal lobe of the right hemisphere (*β*=0.22; range between cortex areas [0.19, 0.27]). For younger subjects, eye contributions were increased in the superior parietal lobe of the left hemisphere (*β*=-0.19). Under the assumption that these observed effects are a result of speech-specific ocular-neural mechanisms, we expect a different pattern and magnitude of ocular contributions to brain activity during resting state recording. However, when predicting resting state MEG data with resting state eye movements, only few regions showed age-related effects and the direction of these effects was not systematic (see supplementary information, Figure S2)

**Figure 4:**
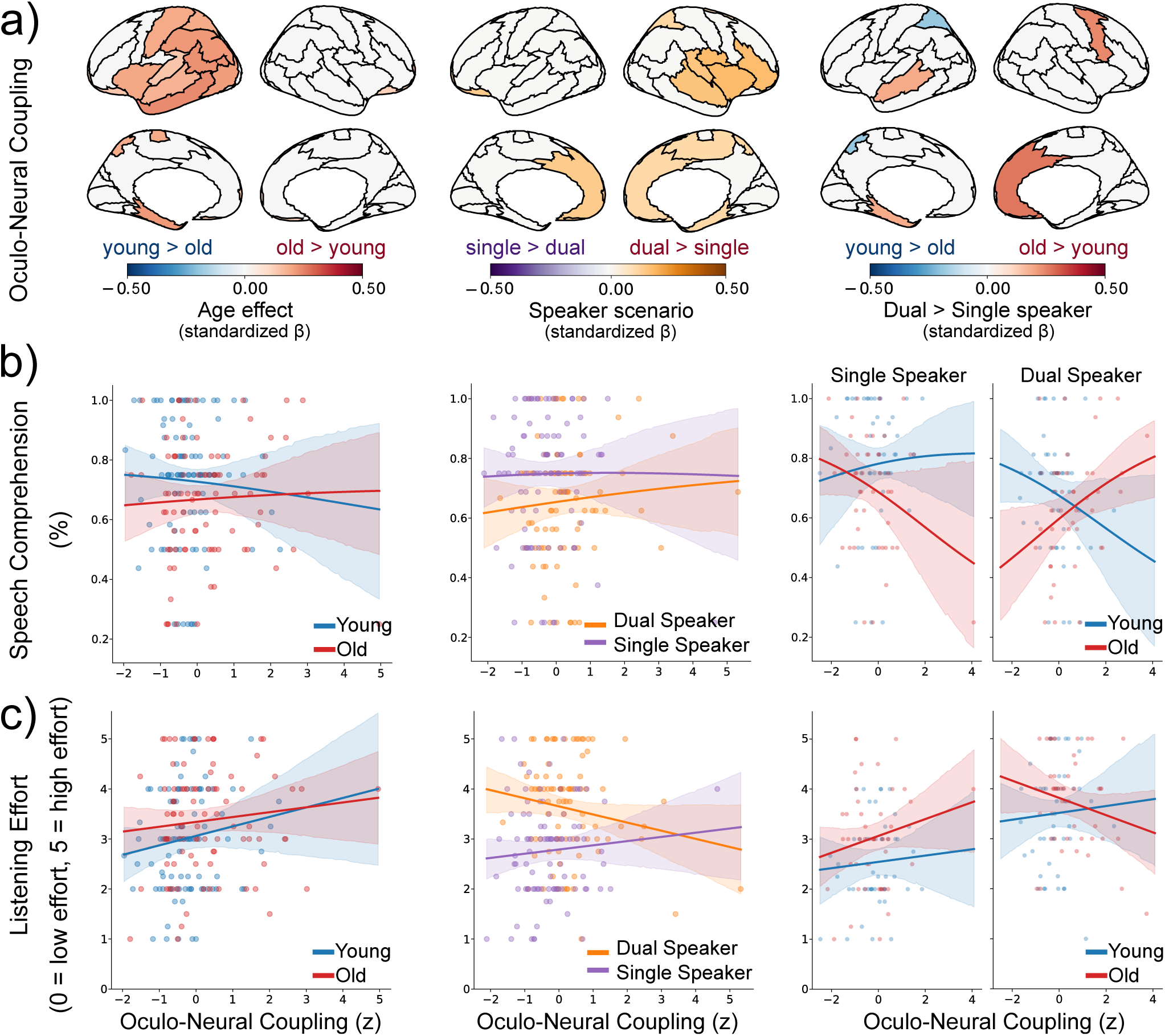
Oculo-Neural Coupling by age group and speaker scenario and its relation to speech comprehension and task effort scores. Statistics were obtained using Bayesian hierarchical models based on TRF model prediction accuracies. Only those areas revealing significant differences in Oculo-Neural Coupling between age groups and conditions were then considered for the respective analysis predicting the behavioral outcomes. **a)** Oculo-Neural Coupling. Colored cortex areas represent the mean posterior value for each area. White regions represent non-significant cortex areas where the posterior distribution overlapped with the region of practical equivalence. Left panel: Contribution of eye movements to neural activity as a function of age. The prediction of brain activity is higher for older participants, specifically in the left temporal, occipital and parietal lobe. Middle panel: Contribution of eye movements as a function of speaker scenario. Weak effect in favor of the dual speaker scenario in right frontal and temporal areas. Right panel: Differences in the contribution of eye movements between speaker scenarios as a function of age. Older participants show larger differences in the left temporal and right frontal lobe. Younger subjects exhibit a stronger contribution in the left inferior parietal lobe. **b)** Points represent individual observed values and lines are posterior predictions of the model. Shaded areas represent the 94%HDI intervals of those posteriors. The relationship between subjective speech comprehension scores and Oculo-Neural Coupling was significantly modulated by speaker scenario and age group. In dual speaker scenarios, higher Oculo-Neural Coupling was associated with increased speech comprehension in older but not in younger adults. **c)** There was no relationship between ratings of listening effort and Oculo-Neural Coupling.

In summary, these findings demonstrate that eye movements systematically predict neural activity during speech processing while listening to speech. The localization of these effects, along with their enhancement in older adults and under challenging listening scenarios, strongly suggests that eye movements support speech processing when listening demands are high. These results provide evidence for adaptive cortical modulation by eye movements that cannot be fully explained by the acoustic envelope. This reveals a new perspective on the contribution of oculomotor signals to the temporal processing of speech.

### 2.4 Oculo-Neural Coupling is related to enhanced speech comprehension in older adults and challenging listening situations

To test whether systematic eye movements provide a task-relevant benefit for speech processing, we related the strength of Ocular Speech Tracking and Oculo-Neural Coupling to subjective speech comprehension, task effort scores and hearing loss measured by PTA scores.

There was no relationship between task effort and speech comprehension with neither vertical nor horizontal Ocular Speech Tracking. For an elaborative statistical report, see supplementary information (Table S1).

In the previous results on Oculo-Neural Coupling we observed modulation by age, speaker scenario, and their interaction in different brain regions. To further investigate whether these effects were related to speech comprehension, we computed three separate Bayesian models, each using a different neural input. Specifically, neural input data for each model were selected in a data-driven manner based on the brain regions showing effects in either age group, speaker scenario, or the interaction between the two in the preceding analyses. Neither of the respective interactions with age or speaker scenario were significant (Figure 4b, left and middle panel; see the supplementary information for an overview of the summary statistics (Table S3)). However the relationship between Oculo-Neural Coupling and speech comprehension changed significantly when considering both, age group and speaker scenarios at the same time (posterior mean=-0.36, 94%HDI=[-0.63, -0.09]). Post-hoc comparisons (see supplementary information, Table S4) revealed that, for older adults, the association between Oculo-Neural Coupling and speech comprehension was more positive in the dual speaker than in the single speaker scenario (posterior mean difference single vs. dual=-0.22, 94%HDI=[-0.39, -0.05]) (Figure 4b right panel). For younger adults, the difference between speaker scenarios was less pronounced, with the posterior distribution spanning over zero (posterior mean difference single vs. dual=0.14, 94%HDI=[-0.06, 0.35]). Within the dual speaker scenario, the association of higher Oculo-Neural Coupling with better speech comprehension was pronounced in older compared to younger adults (posterior mean difference old vs. young=0.21, 94%HDI=[0.04, 0.38]). In the single speaker scenario, the relationship between stronger Oculo-Neural Coupling and better speech comprehension was weaker for older compared to younger adults (posterior mean difference=-0.15, 94%HDI=[-0.37, 0.08]), although this difference was more uncertain, with the 94%HDI including zero. These results suggest that higher Oculo-Neural Coupling improves speech comprehension for older adults in the presence of a competing speaker.

Although older adults generally reported higher task effort than young adults (*β* old vs. young=0.26, 94%HDI=[0.07, 0.58]) and task effort was increased during dual speaker scenarios (*β*=-0.81, 94%HDI=[-1.00, -0.61]), there was no relation to Oculo-Neural Coupling (Figure 4c). Across age groups and speaker scenarios, 94%HDIs for the effects of Oculo-Neural Coupling on task effort overlapped with zero. However, within older adults, a trend of lower reported effort during the dual speaker scenario with enhanced Oculo-Neural Coupling was observable. For an overview of the statistics regarding the relationship between Oculo-Neural Coupling and task effort, see supplementary information, Table S3).

Given that PTA scores were predominantly available for older participants, analyses including hearing status were restricted to this age group. Within older adults, greater age was associated with greater hearing loss (Figure 5). We did not observe a relationship between PTA scores and vertical or horizontal Ocular Speech Tracking. When investigating the relationship between Oculo-Neural Coupling with PTA scores, a small main effect was present in the medial temporal lobe and complex and neighboring visual areas (*β*=0.20, range between cortex areas [0.16, 0.24]), showing an increase in Oculo-Neural Coupling with increased hearing loss (Figure 5b). At mean PTA scores, Oculo-Neural Coupling was stronger in the dual speaker scenario (*β*=0.16; range between cortex areas [0.12, 0.26]). There was no significant interaction between hearing loss and speaker scenario. Given the expected association between age and hearing loss, this finding further suggests that, even within the subsample of older adults, stronger Oculo-Neural Coupling is associated with greater age-related auditory decline.

**Figure 5:**
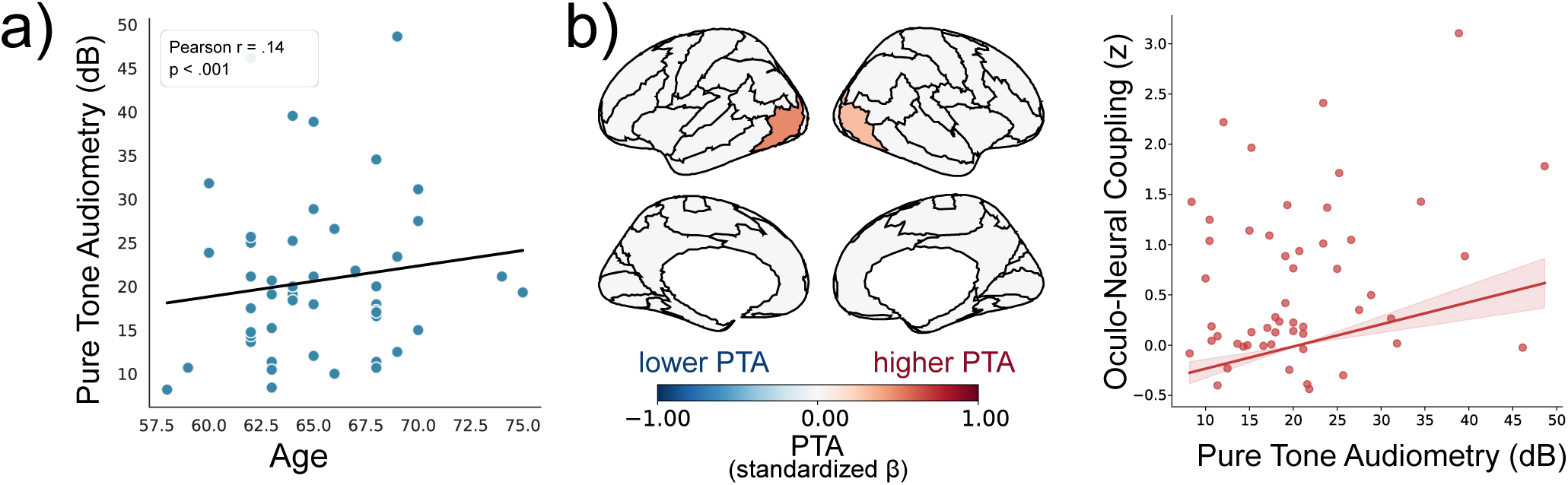
Hearing status in relation to Age and Oculo-Neural Coupling. **a)** Age was positively correlated with increased hearing loss (higher PTA values) within older participants with available PTA values. **b)** Effects of PTA on Oculo-Neural Coupling. Higher PTA scores were significantly associated with increased prediction of brain activity in occipital regions.

Taken together, these findings suggest that Oculo-Neural Coupling, rather than Ocular Speech Tracking, may be particularly relevant for speech processing in older adults under increased listening demands. This was reflected in higher prediction accuracies with greater hearing loss and, more notably, in the presence of competing speakers, where only older adults showed improved speech comprehension with increasing Oculo-Neural Coupling. In younger adults, by contrast, the relationship between Oculo-Neural Coupling and speech comprehension was less dependent on the speaker scenario. This pattern supports the idea that this oculo-neural temporal parsing mechanism plays a relevant role in successful speech processing.

### 2.5 Robustness analysis

We further assessed whether the observed effects of eye movements on neural activity during listening were robust or instead could be explained by residual eye movement related artifacts in the MEG (i.e. volume conduction) even after the removal of eye-related components through ICA. We therefore examined TRF weights from the model with eye movements as the predictor and neural activity as the response. If the observed effects were attributable to volume conduction, we would expect to observe a sharp peak in the absolute TRF weights around zero time lag. Although visual inspection revealed no such peak (see supplementary information, Figure S3), we further investigated the possibility of an oculomotor artifact by statistically comparing the average absolute z-standardized weights in the interval from -50 to 50 ms with those in the preceding time interval from -150 to -100 ms. If the weights reflected a substantial artifact around zero time lag, we would expect them to be significantly higher in the interval around zero. However, this was not the case in most cortical regions across speaker scenarios and age groups (see supplementary information, Figure S4 and S5). Moreover, the regions showing significant differences between the two time intervals did not add up to a meaningful pattern across speaker scenarios and age groups, providing further evidence that the observed effects were unlikely to be explained by volume conduction.

Another potential factor that could be driving our observed effects is a population level difference in oculomotor behavior. In fact, older adults showed significantly more segments of missing data, despite the rigorous preprocessing procedure that excluded trials with excessive blinking, large gaze dispersions, or consecutive data loss of more than a second. This age related difference in data quality, however, is in line with literature describing challenges in eye tracking in aging (Shoenfelt et al., 2025). Aging is associated with functional and morphological changes in the eyes, which can result in poorer eye tracking data with age. Factors such as increased blinking due to dry eyes or droopy eyelids as well as visual impairments all contribute to higher data loss and lower spatial accuracy. To make sure that this inequality of interpolated eye tracking data was not associated with any of our observed effects that included eye tracking data from both age groups, we computed spearman correlation between TRF model accuracy scores of Ocular Speech Tracking, and MEG data predicted by eye movements, respectively, and the percentage of interpolated samples within the eye tracking data per subject. None of these correlations were significant (see supplementary information, Figure S3).

## 3 Discussion

Speech processing difficulties observed in older adults cannot be fully attributed to age-related hearing loss and differences in Neural Speech Tracking. This suggests that additional mechanisms may contribute to speech processing, particularly under challenging listening conditions. In previous studies (Gehmacher et al., 2024; Schubert et al., 2026), we have demonstrated an attention-dependent link between listening to speech and eye movements, suggesting an active role in speech processing. However, speech-related eye movements and their integration into neural activity are not fully understood and findings have been limited to younger populations. Therefore, this study set out to investigate whether eye movements provide a supportive function for an aging auditory system during speech processing beyond neural tracking of the amplitude envelope. We demonstrated the persistence of Ocular Speech Tracking in older adults, as well as an increased coupling between ocular and neural activity. Ocular Speech Tracking and Oculo-Neural Coupling, particularly in older adults, was enhanced during the presence of a competing speaker. The increase in Oculo-Neural Coupling for older adults was further related to increased speech comprehension, indicating a supportive recruitment of eye movements for neural speech processing.

The central hypothesis of this study is that eye movements support speech processing and thereby help older adults compensate for difficulties under challenging listening conditions. O’Connell et al. (2020) and Leszczynski et al. (2023) demonstrated that oculomotor activity can modulate excitability in the auditory cortex, providing a potential physiological link between oculomotor behavior and auditory processing. Eye movements could support speech processing through at least two, potentially complementary mechanisms: As a first candidate mechanism we consider the already established Ocular Speech Tracking, reflected in a closer relationship between eye movements and the speech signal. Alternatively, considering a previously less studied mechanism, speech processing could benefit from enhanced coupling between eye movements and neural activity, reflecting a closer relationship between oculomotor behavior and auditory cortical processing.

### 3.1 Ocular Speech Tracking remains stable in older adults but does not account for age-related speech processing differences

Regarding the first potential mechanism, namely that oculomotor tracking actively supports listening, we would expect older adults to show stronger Ocular Speech Tracking. This expectation is based on the greater auditory challenges typically faced by older adults. Consistent with previous work, we found that eye movements selectively track the speech envelope of an attended speaker in the absence of speech related visual information. Ocular Speech Tracking was evident in both younger and older adults. In both age groups, only horizontal eye movements displayed a significant preferential tracking of the target versus the distractor speaker, suggesting its relevance for speech stream segregation. Older adults did not display a significantly stronger Ocular Speech Tracking, although in horizontal eye movements, effects in older adults were larger across all speaker scenarios compared to younger adults. However, this finding suggests that age-related changes in the contribution of the oculomotor system to speech perception are insufficiently explained by stronger or more precise speech-related eye movements per se. To further evaluate the functional relevance of Ocular Speech Tracking, we related individual tracking strength with subjective measures of speech comprehension. We assessed subjective speech comprehension using accuracy scores from True vs. False statements. Even though in prior studies (Gehmacher et al., 2024; Schubert et al., 2025), intelligibility and speech comprehension were related to Ocular Speech Tracking, we did not replicate this finding in our data. Further, the existing literature does not present a consistent picture, as the direction of the reported effect diverged between studies. However, in our data and in Schubert et al. (2025), the speech stimuli and speech comprehension assessment were different than in Gehmacher et al. (2024). Thus, it is possible that methodological differences, including variations in the operationalization of comprehension and speech materials, partly account for these discrepancies. Taken together, the present findings provide further evidence that the oculomotor system is systematically engaged during speech perception and is particularly sensitive to attentional demands in multi-speaker environments. At the same time, the lack of significant age-related differences in Ocular Speech Tracking itself indicates that older adults do not compensate for auditory challenges through an enhanced coupling between eye movements and speech alone. Instead, if the oculomotor system plays an increasingly supportive role in aging, this effect is likely driven by its coupling with neural speech processing mechanisms.

### 3.2 The selective modulation of neural activity by eye movements is pronounced in older adults

While Ocular Speech Tracking was preserved across age groups, the integration of ocular activity into cortical processing showed a clear age-related increase. As described in section 4.5, we investigated the residual relationship between eye movements and brain activity beyond that explained by the envelope. Within this framework, we found stronger Oculo-Neural Coupling in older participants. The locations of these age-dependent contributions, particularly in left parietal and temporal areas, closely align with findings reported by Schubert et al. (2025) and Gehmacher et al. (2024). These regions encompass primary and secondary auditory areas, as well as parts of the frontal lobe extending into inferior prefrontal regions. These regions are involved in auditory processing, with their left-hemispheric predominance further supporting their relevance to speech and language processing. Furthermore, activity at the left temporo-parieto-occipital junction implicates language-related processing (De Benedictis et al., 2014). Together with activity in parietal regions associated with attentional processes, these findings suggest an active engagement of eye movements during neural speech processing. In Neural Speech Tracking, increased tracking with age - a finding we replicated in our data - is often interpreted as reflecting compensatory mechanisms (Kuchinsky and Vaden, 2020; Pichora-Fuller et al., 2016). If increased cortical tracking indeed reflects the brain’s attempt to compensate for reduced connectivity and altered sensory input, a similar compensatory function may extend to Oculo-Neural Coupling. Collectively, these findings indicate that the oculomotor system is closely integrated into the neural processing of speech and that its contribution is increased with age. Such a pattern is consistent with adaptive accounts of cognitive aging, such as the Scaffolding Theory of Aging and Cognition (STAC-R; Park and Reuter-Lorenz, 2009 and Reuter-Lorenz and Park, 2014), which propose that the aging brain dynamically engages additional circuitry to maintain function in the face of neural and sensory decline.

### 3.3 Eye movements support speech processing when listening is challenged

An aspect that may further explain the age-related increase in ocular contributions is age-related deterioration of the auditory pathway (Presacco et al., 2016b; Strouse et al., 1998), which can lead to subclinical or clinical age-related hearing loss. Within the subsample of older adults, greater hearing loss was generally associated with stronger involvement of eye movements during speech processing, suggesting increased reliance on oculomotor support as auditory input becomes less reliable. In contrast, hearing ability was not significantly associated with Ocular Speech Tracking, suggesting that hearing loss may be more closely related to the neural involvement of eye movements than to their temporal tracking of speech. A limitation in this result is the diminished availability of PTA data. Hearing thresholds were only available for a subset of older adults and thus could not be directly compared with those of the younger adults. However, the younger group consisted of a student sample, in which a large variability in hearing ability is not expected. Data from other studies conducted in our lab indicate that 97% of younger adults (N = 199) have hearing thresholds within the range of typical hearing (see supplementary information, Figure S7 for a depiction of this statistic). Nevertheless, future research should investigate the relationship between Oculo-Neural Coupling and hearing ability in a sample with a wider range of hearing statuses to confirm and extend these findings. Beyond measured hearing thresholds, hidden hearing loss may represent an additional contributor to the observed age effect. This phenomenon is characterized by degeneration of synapses between inner hair cells and auditory nerve fibers despite clinically normal hearing thresholds (Liberman et al., 2016; J. Liu et al., 2024). Consequently, people with hidden hearing loss may exhibit normal PTA values despite experiencing deficits in auditory processing that would have remained undetected in our sample. This possibility is particularly relevant in dual speaker listening, a situation which places high demands on the auditory system and can be especially challenging for individuals with hidden hearing loss. Moreover, healthy aging is associated with similar patterns of degeneration in auditory nerve connections, potentially increasing older adults’ vulnerability to such deficits (Wu et al., 2019). In light of this, our findings suggest that older adults increasingly recruit eye movements to support processing as auditory pathways degrade.

Independently from hearing status, stronger Oculo-Neural Coupling was particularly evident under increased listening demands. In contrast to Neural Speech Tracking, Oculo-Neural Coupling was enhanced in the dual speaker scenario, mirroring the attentional effects we observed in Ocular Speech Tracking. This provides further evidence that ocular involvement is especially relevant in complex auditory scenes, which are known to require more cognitive resources (Bergman et al., 2021; Bronkhorst, 2015). This interpretation is consistent with the functional associations of the brain regions involved. The effects of a competing speaker on Oculo-Neural Coupling were observed in the dorsolateral and inferior frontal gyri, regions associated with working memory (Duncan and Owen, 2000; Miller and Cohen, 2001; Owen, 1997). Furthermore, the age-related increase of Oculo-Neural Coupling was particularly pronounced in the medial prefrontal gyrus, among other regions. One possible explanation is that the increased listening difficulties older adults experience in noisy environments, also reflected in the higher average listening effort reported by this age group, require more active listening and greater allocation of cognitive resources, including working memory (Goossens et al., 2017). This interpretation is consistent with previous studies reporting enhanced Neural Speech Tracking under increased working memory load (An et al., 2025; Y. Liu et al., 2022) and greater frontal involvement during speech processing as auditory scene complexity increases (Hauswald et al., 2022; Vanthornhout et al., 2019). Frontal engagement during cortical speech processing in older adults has previously been interpreted as reflecting compensatory mechanisms (Peelle et al., 2010; Wong et al., 2009). Connecting these findings to our proposed mechanism of active temporal structuring through oculomotor activity, it is noteworthy that working memory has been shown to modulate and be reflected in saccadic behavior (Ede, 2026; Theeuwes et al., 2009). Additionally, in younger subjects, Oculo-Neural Coupling in the dual speaker scenario was increased in the left superior parietal lobe, a region associated with the oculomotor system by guiding spatio-visual attention. Our proposed mechanism for Ocular Speech Tracking and Oculo-Neural Coupling, namely active sampling of auditory information, differs from the visual parsing processes typically associated with working memory and spatio-visual attention. Nevertheless, overlapping neural networks may contribute to the attentional modulation of oculomotor tracking in a similar manner. In contrast to our interpretation that the engagement of frontal and attention-related areas is a reflection of increased listening demands, self-reported listening effort was not significantly associate to Oculo-Neural Coupling. However, this is in line with previous findings (Schubert et al., 2025) and may reflect the limited sensitivity of self-report measures. Future studies could therefore benefit from incorporating more objective markers of listening effort, such as heart-rate variability or pupillometry (Ma et al., 2024; Zekveld et al., 2014). Beyond attention-related areas, differences between speaker scenarios were particularly pronounced in temporal regions in older adults, including auditory association areas, as well as in premotor areas. The stronger association of these regions with eye movements under increased listening demands is consistent with a role for sensorimotor mechanisms in the parsing of auditory information. When considering the strength of Oculo-Neural Coupling in the mentioned regions, we observed a modulation of its relationship with speech comprehension by age group and speaker scenario. Specifically, stronger Oculo-Neural Coupling predicted better speech comprehension in older participants in the dual-speaker scenario, further supporting its behavioral relevance. In summary, these findings suggest that Oculo-Neural Coupling under increased listening demands involves both cognitive control and sensorimotor networks. This supports the notion that eye movements contribute to speech processing not only through active temporal structuring but also through interactions with neural mechanisms involved in attention and working memory, particularly in older adults. This phenomenon is not isolated from behavioral consequences, but instead showed a direct link to improved speech comprehension.

### 3.4 What does Oculo-Neural Coupling capture?

To investigate the idea that the eye movement–brain relationship reflects something more than shared sensitivity to acoustic amplitude fluctuations, we removed the variance of the corresponding speech envelope from our combined model. It remains unknown which specific speech features are reflected by this Oculo-Neural Coupling. Eye movements may track aspects of heard speech that are not captured by the speech envelope, as this representation omits fine-grained spectral and temporal information. Beyond these acoustic features, speech also contains temporal structures and regularities that are not fully represented by its amplitude envelope. These include phonetic and syllabic organization, prosodic structure, and higher-level hierarchical linguistic structures, as well as statistical regularities that support the prediction and segmentation of continuous speech (Ding et al., 2016; Keitel et al., 2018; Shukla et al., 2007). Eye movements may therefore be coupled to auditory cortical activity through a shared sensitivity to the temporal organization of speech, potentially aiding in tasks such as the organization of words into phrases and sentences. In addition, missing spectral spectral features related to speaker identity, such as fundamental frequency (*F*_0_) and vocal tract length, may be relevant in this regard (Schweinberger et al., 2014). Studies with hearing impaired individuals in turn argue that a lack of perception of speech features beyond the envelope is one of the reasons that complicate speech perception in multi speaker situations (Gaudrain and Bașkent, 2018). Whether eye movements are specifically sensitive to these features remains an open question and warrants further investigations.

Given the relative novelty of research on ocular contributions to speech processing, we opted for a series of additional analyses to provide further support for the robustness of our findings. To rule out possible effects of volume conduction during the simultaneous recording of eye movements and MEG data, we predicted the MEG-measured neural activity with eye movements. Neither visual nor statistical investigation of the respective time series revealed a significant increase in prediction accuracy at zero latency - a pattern expected if our results were driven by volume conduction. Additionally, none of our TRF models including eye movements seemed to be sensitive to the naturally occurring data loss in continuous eye tracker recordings, hence helping to rule out the possibility that our observed effects are driven by blinks or are a result of underpowered analysis. Further, the different patterns of brain activity related to eye movements between auditory stimulation and silence during resting-state emphasize that Oculo-Neural Coupling is indeed related to speech processing. Collectively, these findings suggest that Oculo-Neural Coupling reflects a robust and speech-related phenomenon that extends beyond shared tracking of the speech envelope, potentially suggesting sensitivity to higher-order acoustic and linguistic structures.

### 3.5 Summary

The present study demonstrates that Ocular Speech Tracking is not merely a by-product of Neural Speech Tracking, but rather represents a distinct aspect of speech processing, showing differential modulation by age and speaker scenario. Our results indicate that ocular activity contributes to neural speech processing beyond an envelope-based account and that this contribution is greater in older adults, particularly in the presence of competing speech. Rather than showing a simple age-related increase in Ocular Speech Tracking, the findings suggest an age-dependent change in the extent of oculomotor activity being integrated into neural processing of speech. These findings advance our understanding of the functional role of eye movements in auditory cognition and contribute to a more integrated framework of the mechanisms that underlie speech perception. We interpret the observed eye movement patterns during speech processing as a mechanism of active sampling (Schroeder et al., 2010), and propose that oculomotor activity may have a supportive function in the temporal segmentation of auditory input. Beyond their theoretical implications, our findings also raise important questions for future research. If ocular contributions prove critical for successful speech perception, particularly under adverse listening conditions, its relevance should be explored in populations characterized by attentional deficits, speech-processing difficulties, or hearing impairment. In summary, our results suggest that the oculomotor system becomes increasingly engaged when hearing is complicated — whether due to an aging auditory system or a competing speaker scenario.

## 4 Methods

### 4.1 Participants

In total, 124 individuals participated in the study. Because of poor eye tracking data quality, hardware issues and incomplete study participation, the final sample considered for the current analysis consisted of 110 participants. The two age groups were recruited as part of different studies. Younger participants (N=50) represent a student sample ranging in age from 22 to 35 (M=26.59; SD=2.57), overlapping with a sample recruited and analyzed in Schubert et al. (2026). The older participants (N=60) were recruited from a large-scale health study (Paracelsus 10.000, Frey et al., 2023), their age ranging from 55 to 75 (M=64.83, SD=3.75). Despite the separate recruitment, the setup, experimental design, and stimulation and recording hard- and software were identical between groups. The sex distribution between both age groups were comparable (old: 42% females, 58% males; young: 48% females, 52% males). All participants were German native speakers and reported (corrected to) normal vision. Hearing status was reported as unimpaired by younger participants and assessed via PTA scores in older participants. Due to time restrictions in the laboratory schedule PTA scores were not assessed for all subjects. The subset of participants within the older adults for whom we had available PTA data (N=53) was of a mean age M=65.14 (SD = 3.57). The average PTA values across ears and frequency were in mean M=20.61 (SD = 8.97) dB hearing level.

None of the participants reported a history of neurological or psychiatric disorders. Written informed consent was obtained from all participants. The experiment was approved by the ethics committee of the University of Salzburg and conducted in accordance with the Declaration of Helsinki. Participants in the student sample received either 10€/h or course credit as reimbursement.

### 4.2 Experimental procedure

The experimental procedure is identical to the one described in Schubert et al. (2026). Including preparation time and debriefing, the whole experiment lasted about 2.5 hours. Because of the separate recruitment and testing of both age groups, hearing ability was only assessed in the older adults. This was achieved by performing a standard PTA using the AS608 Basic clinical audiometer (Interacoustics, Middelfart, Denmark).

Participants were fitted with five head position indicator (HPI) coils on their scalp. Anatomical landmarks (nasion and left/right pre-auricular points), HPI locations, and around 300 additional head shape points were sampled using a Polhemus Fastrak Digitizer (Polhemus https://polhemus.com) to map individual head shapes. In addition, vertical and horizontal electrooculography (EOG) and electrocardiography (ECG) electrodes were recorded for artifact removal. The MEG recording session started with calibration of the eye-tracker followed by a five-minute resting-state recording and an estimation of the individual loudness threshold, using a pure tone of 1,043 Hz. This threshold was estimated by fitting a psychometric function to the participants response at different dB levels (did hear versus did not hear) (Green, 1993). This was done to ensure that the stimulus presentation was always at a comfortable and safe level. During the whole session, participants were instructed to look at the black fixation cross in the center of the gray screen and to blink as little as possible while still remaining comfortable.

A resting-state recording was followed by two blocks of passive listening to tone sequences of different entropy levels to estimate individual prediction tendencies while participants watched a landscape movie. This part of the experiment is not relevant for the present study and thus will not be explained in more detail (see Schmidt, Demarchi, et al., 2026; Schubert et al., 2023). In the main part of the experiment, participants listened to four different stories that were presented by one of two speakers (male or female) and in separate blocks. The order of the blocks, as well as the target speaker voice (male vs. female) and the exact audio book excerpt were randomized. Within each block, two trials with a continuous storyline were being presented. Each of the trials corresponded to either a single speaker only, or a dual speaker scenario. The distractor speaker was always of the different sex than the target speaker and was presented 20 s after target speaker onset (Figure 1). All stimuli were presented binaurally at equal volume (i.e., at phantom center), 40 dB above the individual hearing threshold for both ears. Participants were instructed to attend to the first speaker and their comprehension was tested by a question at the end of each trial. Every assessment contained 4 sentences that were asked to be rated true or false (e.g., “Sofies Katze heißt Tom.” (Sofie’s cat is named Tom.), “Die Inuit gelten als ausgeglichene und fröhliche Menschen” (The Inuit are considered to be calm and cheerful people)). In addition, participants were asked to rate the perceived task difficulty on a 5-point Likert scale at the end of each trial. The experiment was coded and conducted with the Psychtoolbox3 (Brainard, 1997), with an additional class-based library (‘Objective Psychophysics Toolbox’, o_ptb) on top of it (Hartmann and Weisz, 2020).

### 4.3 Stimuli

We utilized audio recordings of excerpts from German books and short stories. The dataset included six distinct and internally consistent target stories (each approximately 10 minutes in length) and 18 distractor stories (each around three minutes in length). All recordings were captured using a t.bone SC 400 studio microphone at a sampling rate of 44,100 Hz.

Prior to the experiment, stories were segmented into individual trials lasting between three and four minutes (M=3.46 min; range=3.05–4.07 min). Each of the six target stories was recorded twice, once by a male speaker and once by a female speaker. The 18 distractor stories were distributed among the same two speakers (serving as the second distractor voice in trials where they were not the target speaker). Stimuli were presented in four blocks, each containing two trials. This design ensured that each participant was exposed to two blocks with a male target speaker and two with a female target speaker (Section 4.2).

### 4.4 Data acquisition and Preprocessing

Brain activity was recorded using a whole-head MEG system (Elekta Neuromag Triux, Elekta Oy, Finland) within a standard passive magnetically shielded room (AK3b, Vacuumschmelze, Germany). MEG data were acquired at a sampling rate of 1 kHz, with hardware filters applied from 0.1 to 330 Hz. The system consisted of 102 magnetometers and 204 planar gradiometers arranged orthogonally across 102 sensor locations.

Eye tracking data from both eyes were acquired using a Trackpixx3 binocular tracking system (Vpixx Technologies, Canada) at a sampling rate of 2 kHz with a 50 mm lens. Participants were seated in the MEG scanner at a distance of 82 cm from the screen. To reduce head movement, their head was stabilized with a strap fixed below the chin, keeping the head stable inside the MEG helmet. Each experimental block started with a 13-point calibration / validation procedure that was used throughout the block. Eye tracking systems usually return data representing eye movements in a 2D coordinate system, resulting in separate time series for vertical and horizontal planes. Because different neural circuits, and hence distinct functionalities, underlie both directions of eye movements (Arai et al., 1994; Rottach et al., 1996; Takahashi and Shinoda, 2018), we further treated them separately in our data analyses. Usual measures of eye tracking quality include the precision and accuracy with which an eye tracker can measure the exact gaze point on a screen, as well as the number of lost samples in a recording (Holmqvist et al., 2012). Since we were not interested in investigating visual behavior, the most important measure of data quality in this study was data loss. We therefore defined exclusion criteria for excessive blinking or other sources of data loss (*>* 50% of samples within a trial were missing), eye movements strongly deviating from the fixation cross (*>* 50 % of samples within a trial exceeded 1/3 of screen size on the horizontal or vertical plane), as well as trials containing at least one occurrence of subsequent missing samples longer than 1 second. Data loss was automatically detected and annotated by the Trackpixx3 system. We chose the eye with fewer missing data per block, to further improve data quality. On average, for right eyes we observed 16.41% (SD = 14.09%) data loss, for left eyes 15.00% (SD = 14.18%). The selection of the better eye resulted in 59.99% usage of the right eye and 40.01% usage of the left eye. After eye selection, the final average data loss across age groups was 11.54% (old: 13.73% (SD = 9.11%), young: 8.02% (SD = 4.89%)). Missing data events were extended to 50 ms before and 200 ms after each segment, that we added to eliminate potential artifacts around that time window, e.g. caused by blinking or other forms of signal loss. These events in the chosen eye were interpolated with a linear interpolation method. Such interpolations can still introduce artifacts on the edges of the interpolated segments. Therefore, we aimed to clean our data from these artifacts with the following procedure: We predicted the interpolated signal with the automatically generated binary TrackPixx channel for missing data segments in a linear regression model. Afterwards, we subtracted these values, now representing the changes in the signal that are confounded with the edge artifacts, from the measured and interpolated signal. To ensure that our handling of the missing data is not influencing prediction accuracies, we performed a control analysis (see supplementary information, Figure S3). Eye tracking data were downsampled to 1 kHz to match the sampling rate of the MEG and the speech envelope. Since no frequency specific artifacts are expected to be present in eye tracking data, no filtering was applied.

The envelopes of the corresponding speech signal were calculated using the sbl chimera toolbox in python (Smith et al., 2002). The audio files were dissected into nine frequency bands between 100 and 10,000 Hz. These frequency bands are equally distanced on the human cochlea, rescaled to fit the tonotopy using Liberman’s map of the cat cochlea (Liberman, 1982). A Hilbert transform was performed on each frequency band and then averaged to gain an envelope for the whole signal.

Raw MEG data were analyzed using MNE-Python version 1.10.2 (Gramfort et al., 2013) and the wrapper toolbox AlmKanal (Schmidt, Weigl, et al., 2026). For MEG data, Signal Space Separation (SSS) was applied via Maxwell filtering (Taulu and Simola, 2006; Taulu and Kajola, 2005) with appropriate calibration and cross-talk correction files to first identify and remove bad channels and further filter external noise. Additionally, Maxwell filtering realigns the head position between different recording blocks. The continuous raw MEG recordings were band-pass filtered between 0.1 Hz (high-pass, -6 dB cutoff frequency: 0.05 Hz) and 45 Hz (low-pass, -6 dB cutoff frequency: 50.62 Hz) using a one-pass, zero-phase, non-causal finite impulse response (FIR) filter (order: 33000). We used a firwin method and hamming window with 0.0194 passband ripple and 53 dB stopband attenuation. An independent component analysis (ICA) using the fastica algorithm (Hyvarinen, 1999; implemented in MNE-Python version 1.2) was performed to identify and remove artifacts from the data caused by eye-blinks, heart-beat related activity and the train track passing in the vicinity of the laboratory. We limited the number of independent components to 50. Since ICA is sensitive to low-frequency drifts, independent components were calculated on a copy of the data, high-pass filtered at 1 Hz. Components related to cardiac and ocular activity were determined via correlation (r) with concurrent ECG, VEOG, and HEOG recordings. A threshold of r*>*0.4 was applied to detect both ECG and EOG components in the data. Components in which the correlation exceeded that threshold were removed. Since we observed that the passing train generates artifacts at a frequency of 16 Hz, we searched the components for corresponding frequency peaks using pyRasa (Schmidt et al., 2025; a python spectral parameterization toolbox built on IRASA (Wen and Liu, 2016)) and rejected the component for which the z-standardized power around the found peaks exceeded a threshold of 1.

Because the eye tracking, stimulation hardware and MEG systems have slightly divergent internal clocks, an increasing sample shift accumulated over the course of a recording block. To guarantee all data streams were precisely time-locked, eye tracking and meg data streams were first aligned based on shared trigger values throughout the recording blocks, using the mne “realign_raw” method. In a second step, to quantify and correct for the clock drift between the stimulation hardware and the MEG system, we recorded the presented audio signal in a dedicated drift channel. Cross-correlation between the original audio waveform and the signal recorded in this channel was used to estimate both the initial temporal offset and the accumulated clock drift (average offset: 3.40 ms; average drift: 499 µs). Based on these estimates, the MEG data were subsequently resampled to ensure temporal alignment with stimulus presentation. Air transmission headphones were used to avoid disturbance of the magnetic field through electrical transmission. The physical transmission of the audio signal through the headphones causes a measurable delay of 16 ms that we accounted for in the alignment of the audio signal and the data. Continuous recordings were segmented into epochs corresponding to individual speech trials, with precise event timing corrected for distractor onsets where applicable. To match the length of all speaker scenarios and because distractor onset was 20 s after the target speaker in the dual-speaker scenario, the first 20 s of each dual-speaker epoch were excluded in all scenarios. The respective speech envelope was added as an additional channel to the epoch. Epoched data from both domains as well as the envelope were downsampled to 100 Hz. To identify the neural sources contributing to the measured signal, the epochs were projected to source space. In a semi-automatic pipeline, the individual participants’ head shape was co-registered with a “standard” model created by the combination of 40 Magnetic Resonance Imaging (MRI) scans of real brains (fsaverage; Fischl, 2012). This approach has been shown to lead to comparable results when compared to manual co-registration with individual MRI scans (Houck and Claus, 2020). The co-registered head models were further used to calculate the forward solution per recording block. First, we computed the single-layer boundary element model (BEM; Akalin-Acar and Gençer, 2004) to create a BEM solution for the fsaverage template brain. Second, to define the position and orientation of the sources, we created a decimated dipole grid on the grey matter surface using an icosahedron subdivision (ico-4) which includes 2562 sources for both hemispheres. Assuming a cortical surface of 1000 cm^2^, the approximate spacing between the grid points was 6.2 mm, and each voxel occupied 39 mm^2^ of the cortical surface. To control for field patterns related to noisy sources (e.g., human-based or environmental), we weighed each channel by a noise covariance matrix computed on the most recent empty room recording. These recordings are obtained daily by a measurement without any participant for *∼* 2 minutes prior to any daily data acquisition. Depending on the date of testing, the closest measurement was found for each participant and preprocessed in the exact same way (Westner et al., 2022). The noise covariance matrix and the true rank were estimated from the empty room measurement. Together with the data covariance matrix, these were used to calculate the inverse solution using common linearly constrained minimum variance (LCMV) beamformer spatial filters (Van Veen et al., 1997). These spatial filters were then applied to the preprocessed and epoched MEG data to project the signal to source space. Afterwards the source-projected data were parcellated using the HCP-MMP1 atlas (Glasser et al., 2016). The average across vertices for each time-point within each label of the atlas was computed. This was done by finding the dominant direction of source space normal vector orientations within each label of the atlas using single value decomposition and applying a sign-flip to time series at vertices whose orientation is more than 90° different from the dominant direction. For each trial, the corresponding speech envelope was loaded from the trial metadata and sorted to match the corresponding data streams. Before feeding the envelope array to the TRF, it was resampled to match length and sampling frequency of MEG and eye tracking data (i.e., 1000 Hz).

Further analysis steps, including TRF computation and data export, were performed on the preprocessed and epoched data.

### 4.5 TRF models

To describe temporal relationships between eye movements and speech signals under selective attention scenarios, we used TRFs, in line with previous research conducted on Ocular Speech Tracking (Gehmacher et al., 2024; Schubert et al., 2024). TRFs are linear system identification techniques that allow modeling a response, e.g., eye movements, from a stimulus, e.g., the speech envelope, at different time lags (Crosse et al., 2016, 2021). Hence, this method is suitable to test the hypothesis about the involvement of the oculomotor system in temporal parsing of auditory input. For calculating TRF models, we relied on the mTRF-py toolbox (Bialas et al., 2023); a python version of the mTRF toolbox in Matlab (Crosse et al., 2016).

To optimize TRF model performance, trials (averaging approximately 3 minutes) were further segmented into 10 s non-overlapping epochs (Bialas and Lalor, 2025). The amount of data included was balanced across speaker scenarios. A regularized linear regression (ridge regression) approach was used to estimate the response, using the stimulus as a predictor with a time-lag window of -400 to 1000 ms. We chose this window to capture a wide range of possible mechanisms, especially underlying ocular contribution to speech processing. This calculation yielded correlations between the predicted model outcomes and the measured signal, commonly referred to as model accuracy values. To avoid overfitting, the optimal regularization parameter was identified in a 5-fold nested cross validation procedure, with each fold containing separated testing and training data. This cross-validation was carried out on a range of lambda values between 10*^−^*^3^ to 10^6^ in steps of 10^1^. As a baseline for tracking effects, we estimated a null distribution per participant, using the built-in permutation function “permutation_distribution” of the mTRF-py toolbox (Bialas et al., 2023). This was achieved by randomly shuffling the response epochs (i.e. measured signal from eye tracking or MEG) with 200 permutations per fold for neural and 1000 permutations for ocular data, leading to a random matching of stimulus (i.e., the speech envelope) and response epochs. The resulting null distribution of permutated model accuracy values represents the expected values under the assumption of no relationship between stimulus and response (see supplementary information, Figure S6). We then z-standardized the correctly paired model accuracy values against the null distribution, rendering an individually controlled accuracy value. The TRFs outcomes yielded separate model accuracy values for each atlas label in the MEG data and separate values for vertical and horizontal eye movements in the eye tracking data. Since these z-standardized prediction accuracies serve as our measure for speech tracking, we refer to them as Ocular Speech Tracking or Neural Speech Tracking. For investigating Neural and Ocular Speech Tracking, we calculated models predicting neural activity and eye movements, respectively, using the speech envelope as a predictor. To establish connections between eye movements and neural activity during speech processing that are unrelated to the neural envelope tracking, we further calculated a model that included both, the envelope and the eye data as predictors. We subtracted the prediction accuracies of the Neural Speech Tracking model (”envelope predicts brain activity”) from those yielded of the combined model (”envelope and eye movements predict brain activity”), hence creating a new measure referred to as Oculo-Neural Coupling. The z-values resulting from the combined model capture variance uniquely associated with each predictor at the same weight as variance provided by their correlation. Because TRF models use ridge regression to reduce the influence of correlated predictors, variance shared between two predictors, in our case eye movements and the speech envelope, is penalized. Therefore, subtracting the z-standardized prediction accuracies of the Neural Speech Tracking model from that of the combined model provides an estimate of the additional variance in neural activity explained by eye movements beyond the speech envelope (for an overview over the TRF models see Figure 2). This process therefore helps to conceptually distinguish Oculo-Neural Coupling from Ocular and Neural Speech Tracking.

### 4.6 Statistical Analysis

To investigate modulations of Ocular and Neural Speech Tracking by age and attention, as well as the relationship with behavioral variables, we utilized Bayesian hierarchical models (using PyMC (Abril-Pla et al., 2023)) based on the respective z-standardized prediction accuracies from our TRF model results. All behavioral variables were z-standardized before including them as predictors into the Bayesian statistical models. In each model, varying intercepts across participants accounted for between-participant variability. Except for models relating behavioral data to Ocular and Neural Speech tracking and therefore incorporating within subject effects, all effects were assigned fixed parameters. Weakly informative Normal (M=0, SD=1) priors were specified for the regression coefficients. We ensured that *R̂*, a measure of convergence, was smaller than 1.05 for each observation, and that the effective sample size was always above 400, following the guidelines proposed in Vehtari et al. (2021). For Ocular Speech Tracking, reported metrics are posterior estimates of the population-level mean for each combination of speaker scenario and age group, summarized by posterior means and 94% high-density intervals (HDIs). The 94% HDI represents the interval containing 94% of the posterior probability for the parameter given the observed data and the specified model. We consider effects significant when the respective HDI does not include zero. For models including Neural Speech Tracking, we defined a region of practical equivalence (-0.05, 0.05), and considered an effect to be significant if this region did not overlap with the posterior HDI. In this case, reported values are the mean beta coefficients as well the range across significant cortex areas (cf. Schmidt, Demarchi, et al., 2026).

#### 4.6.1 Ocular Speech Tracking

For establishing Ocular Speech Tracking, the fixed intercept was omitted so that each speaker scenario was estimated directly rather than relative to a reference condition, allowing testing against zero. The error term was modeled using a Student’s *t* distribution to improve robustness against outliers. We computed separate models for vertical and horizontal eye movements:

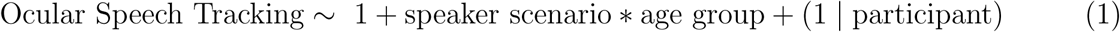

For the subset of available PTA values, we investigated the relationship between Ocular Speech Tracking and PTA data with the following model formula:

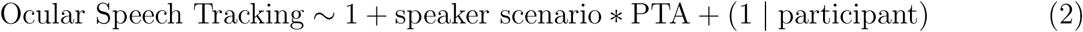

Answers to the 4-option multiple choice comprehension question were saved after each trial and then compared to the correct answers. This yielded an accuracy score between 0 and 4 per participant and speaker scenario. Since participants were instructed to ignore the distractor speaker, no comprehension questions were asked for that speaker. Therefore, we only considered the difference between single speaker target and dual speaker target scenarios. Due to an error in the button press setup, we only received answers from 108 out of 110 participants. The relationship between comprehension accuracy, speaker scenario and Ocular Speech Tracking was investigated with the following model formula:

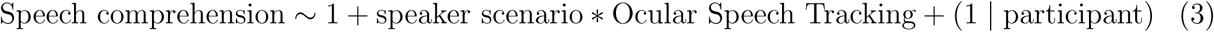

As a measure of task effort, we used ratings from a 5-point Likert Scale averaged across trials. We calculated a Bayesian model to investigate the relationship between the task effort, speaker scenario and Ocular Speech Tracking accuracy values from the TRF models with the following formula:

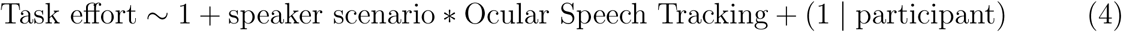

#### 4.6.2 Neural Speech Tracking and Oculo-Neural Coupling

The different labels of the Glasser atlas were assigned to the respective cortex areas in the atlas to account for hierarchical dependency of the labels within each cortex area. In all calculations, we allowed for random intercepts and slopes for each cortex label and used non-standardized parameterization to include a hierarchical level for the cortex parts. The statistical analysis followed the approach of Schmidt, Demarchi, et al. (2026), whose simulation results established the validity of this modeling framework. Age group was effect coded (-0.5 younger group vs. 0.5 older group), as well as the speaker scenario (-0.5 dual speaker target vs. 0.5 single speaker target) to allow interpretation of the effects. To reduce the models’ already high complexity, we only included accuracies based on the dual speaker target and single speaker target scenario for statistical modeling. The model parameters can be described in the following manner:

Let:

- *i* = 1, . . . ,*N* : observations
- *parcel* = 1, . . . ,*R* : parcels (HCP-MMP1 parcellation)
- *cortex* = 1, . . . , *C* : cortices (HCP-MMP1 parcellation)
- *parcel(i)* : parcel of an observation i
- cortex(parcel) : cortex in which a parcel is located
- k indices of the effect labels (model, age group, speaker scenario, age group x speaker scenario)
- y = the model outcome (z-standardized prediction accuracies)

##### Model

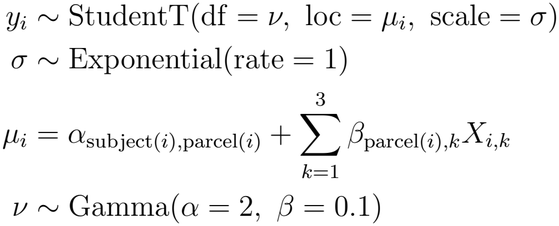

##### Parcel-level priors

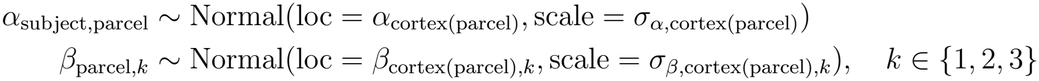

##### Cortex-level priors

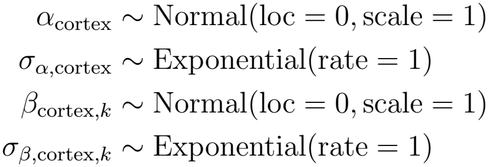

As a first step, we investigated Neural Speech Tracking in the population, using only the z-standardized prediction accuracies yielded by the envelope as a predictor. We therefore calculated the following hierarchical Bayesian model:

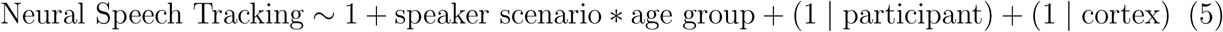

We then subtracted prediction accuracies of the Neural Speech Model from the model with both the envelope and eye movements predicting brain activity. This difference in prediction accuracy, here referred to as Oculo-Neural Coupling, was used as a dependent variable to test for age and attention modulations. Utilizing the same model specifics as for the Neural Speech Tracking (Section 4.6.2), we calculated a Bayesian hierarchical model with the following formula:

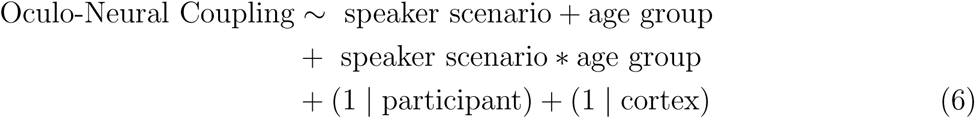

The same model specifications were applied to investigate the cortex-wide relationship between Oculo-Neural Coupling and PTA with the following formula:

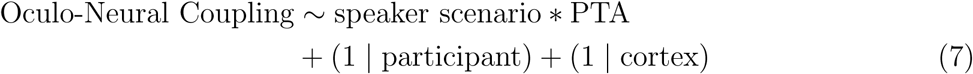

To investigate the relationship between Oculo-Neural Coupling and subjective speech comprehension scores and listening effort, respectively, we extracted prediction accuracies from cortical areas in which we previously found significant effects of age group, speaker scenario, and their interaction on Oculo-Neural Coupling. We then fitted separate Bayesian linear models to predict speech comprehension and listening effort, respectively, using the average Oculo-Neural Coupling across these areas and the corresponding effect as predictors. By restricting the analysis to areas previously shown to be involved in Oculo-Neural Coupling, this data-driven approach further reduced model complexity.

We used the following formulas:

Effect of age group:

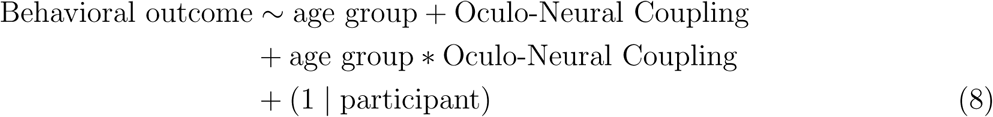

Effect of speaker scenario:

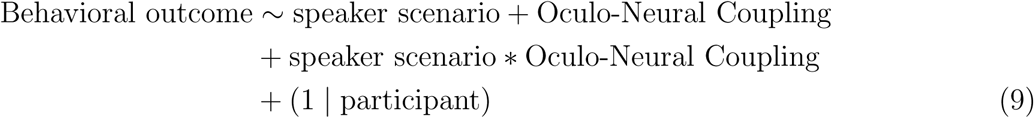

Interaction of age group and speaker scenario:

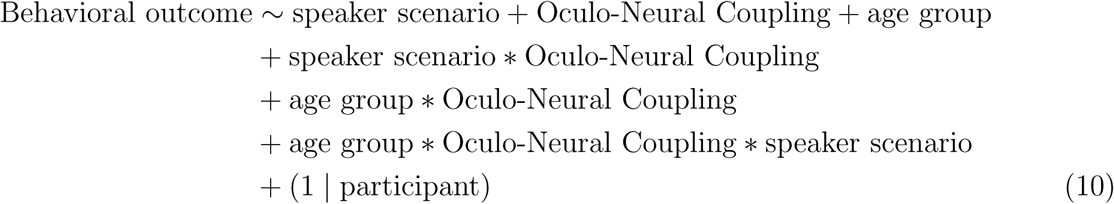

### 4.7 Data Visualization

All the reported plots were created in python (version 3.12.12) using matplotlib (Hunter, 2007) and seaborn (Waskom, 2021) and if required rearranged with the help of affinity designer (https://affinity.serif.com/en-us/designer/). Parcellated brain plots were plotted using custom plotting functions (https://github.com/schmidtfa/ggseg_py.git) that take advantage of GeoPandas (Fleischmann et al., 2026) and ggseg (“Visualization of Brain Statistics With R Packages ggseg and ggseg3d”, n.d.).

## 5 Author contributions

Conceptualization: AE, VH, NW, TH, KI

Methodology: AE, VH, FS, TH, QG

Analysis: AE, VH, FS

Writing the original draft: AE, VH

Review: NW, KI, FS, TH, AH, QG, HH

Supervision: NW, KI, TH, AH, FS

## 6 Acknowledgments

The authors acknowledge the computational resources and services provided by Salzburg Collaborative Computing (SCC), funded by the Federal Ministry of Education, Science and Research (BMBWF) and the State of Salzburg. This research was funded in part by the Austrian Science Fund (FWF) 10.55776/PAT4466224 (”Ocular Speech Tracking”) and by MED-EL Medical Electronics GmbH (Innsbruck, Austria). For open access purposes, the author has applied a CC BY public copyright license to any author accepted manuscript version arising from this submission. MED-EL GmbH provided support in the form of salaries for authors VH and KI and did not play a role in the decision to publish this work. We furthermore want to thank Juliane Schubert and Manfred Seifter for their support in data collection. ChatGPT-5 was used for language editing to improve readability and clarity. The authors reviewed and approved all final wording.

## 8 Data availability

The MEG and eye tracking data obtained at the University of Salzburg will be made publicly available on the https://anc.plus.ac.at/ upon publication.

## 9 Code availability

All code used for the analysis will be made publicly available on Gitlab upon publication.

## 10 Supplementary Information

### 10.1 Supplementary Figures

**Figure S1:**
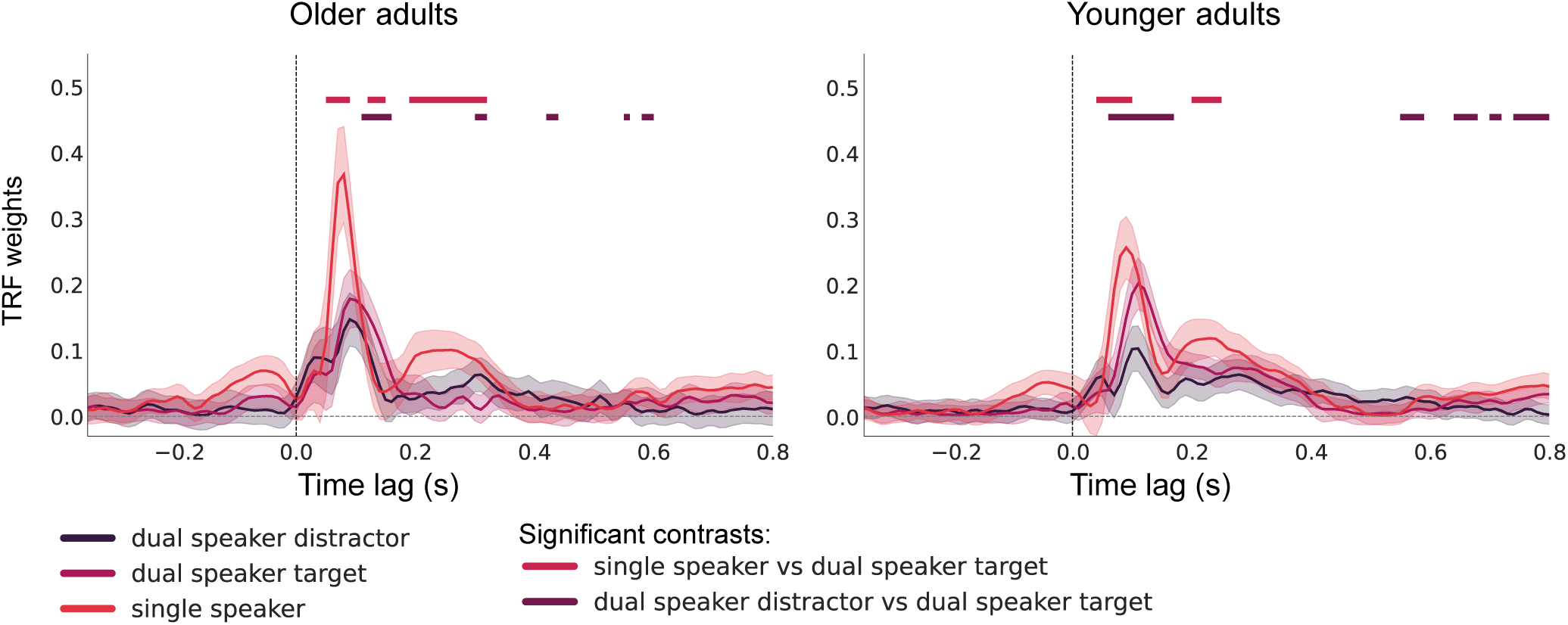
Neural Speech Tracking as shown by weights of the temporal response functions, averaged across auditory parcels, by age group and speaker scenario. For each subject and time point, TRF weights were first averaged across the auditory Glasser labels (considered labels: 52, A1, LBelt, MBelt, PBelt, A4, A5, TA2, STGa, STSda, STS, STSva, STSvp, both hemispheres). To account for repeated measured in our study design, we calculated paired sample t-tests for each time point. Statistical testing was restricted to a time window from 0-800 ms. Time points exceeding an uncorrected threshold of p<.050 were grouped into contiguous temporal clusters. The cluster statistic was calculated as the sum of the absolute t-values across its constituent time points for each cluster, respectively. Randomly reversing the sign of the condition differences independently for each participant generated 5000 within-subject permutations, which were used to assess statistical significance. For each permutation, the largest cluster statistic across the tested time window was retained to construct the null distribution, thereby controlling the familywise error rate across time. Detected clusters were then considered significant if they reached p<.050 at cluster-level. Bars above the curve indicate significant scenario contrasts, a summary statistic can be found in Table S2. Gaussian smoothing of the TRF curves was applied only for visualization of the plotted time courses. For both age groups, model weights were the highest around 50 ms after stimulus onset for attended speakers and followed the flattest trajectory for the distractor speaker.

**Figure S2:**
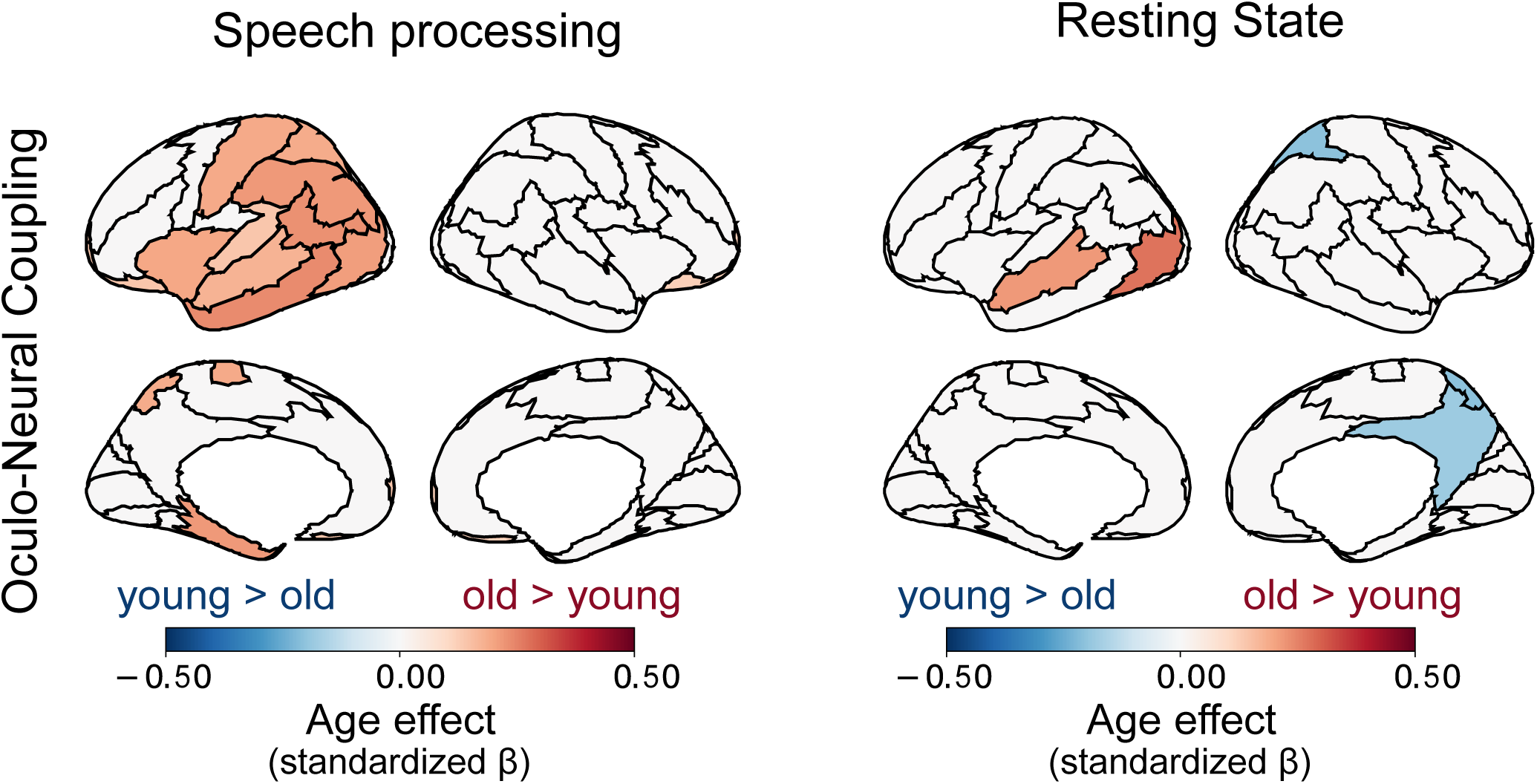
Oculo-Neural Coupling during speech processing versus resting state. During resting state (right panel), Oculo-Neural Coupling was not systematically modulated by age groups and effects were limited to temporal and occipital regions in older adults and parietal regions in younger adults.

**Figure S3:**
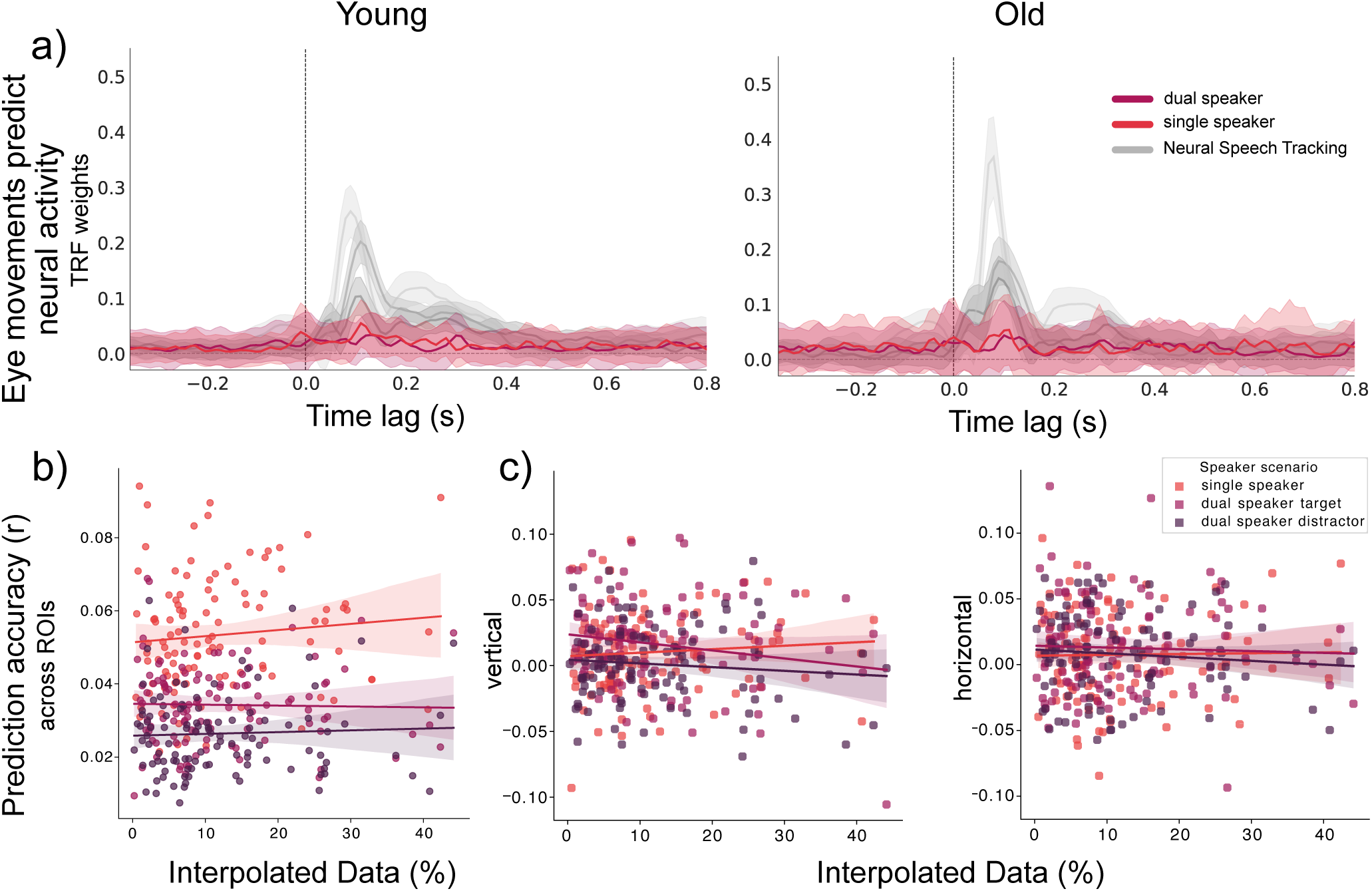
Tests on ocular motor volume conduction artifacts in brain activity and the association with the amount of interpolated data and Ocular Speech Tracking and Oculo-Neural Coupling. **a)** TRF of eye movements predicting brain activity in single and dual speaker scenarios per age group. TRF weights of Neural Speech Tracking are shown in light gray as a reference. **b)** Prediction accuracy scores of a combined model including eye movements and the speech envelope as a predictor for brain activity were not significantly related to the percentage of interpolated data within eye tracking data that went into the analysis for either of the speaker scenarios. **c)** Ocular Speech Tracking prediction accuracy values were not significantly related to the percentage of interpolated eye tracking data in either of the speaker scenarios in both, vertical and horizontal eye movements.

**Figure S4:**
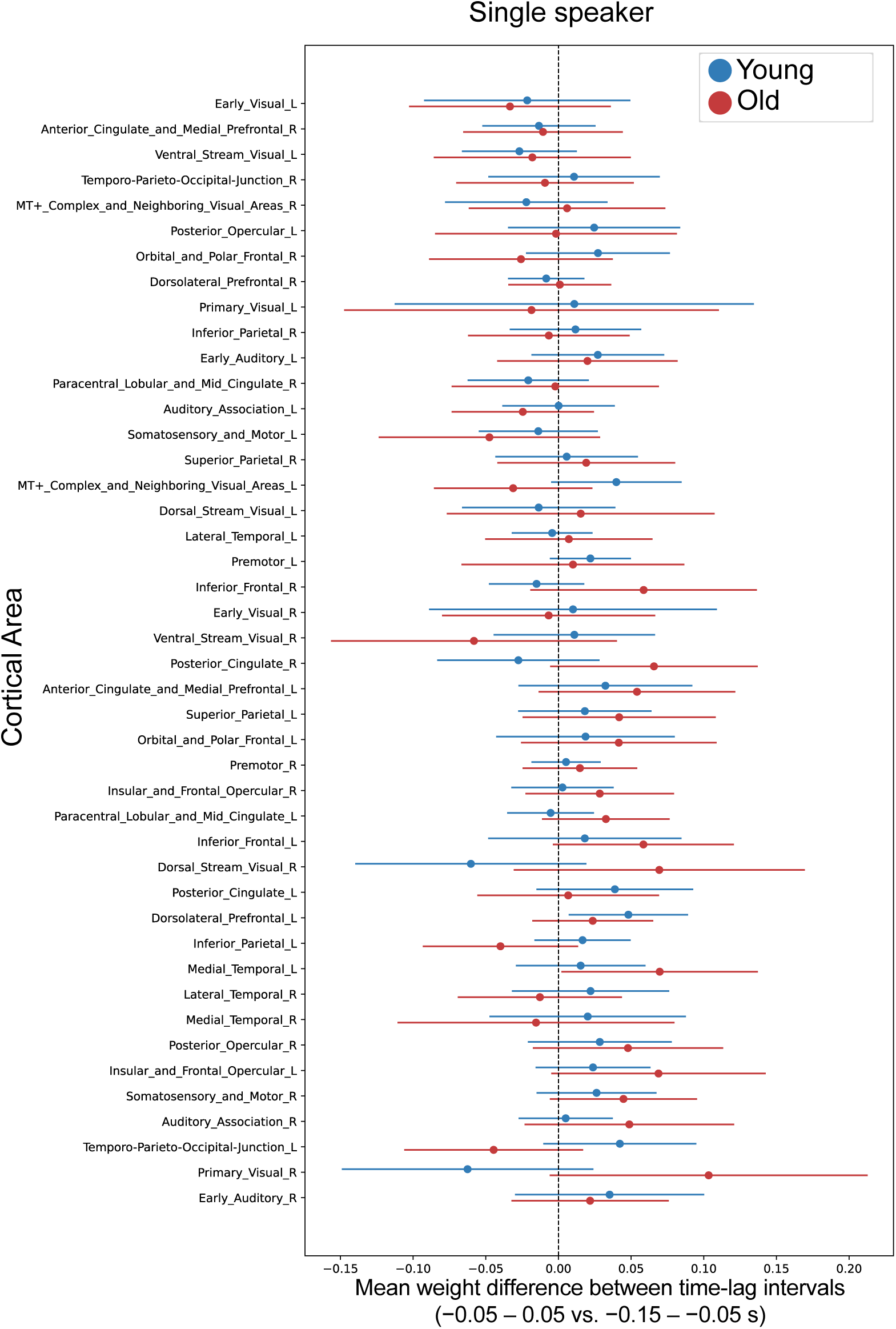
Tests on ocular volume conduction artifacts in brain activity per cortical area within single speaker trials. Dots represent the mean weight difference between time lag the interval of -50 to 50ms and -150 to -50ms per age group and cortical area. Lines represent the 95% confidence interval. None of the cortical regions had a p-value smaller than .05 after fdr-correction across age groups.

**Figure S5:**
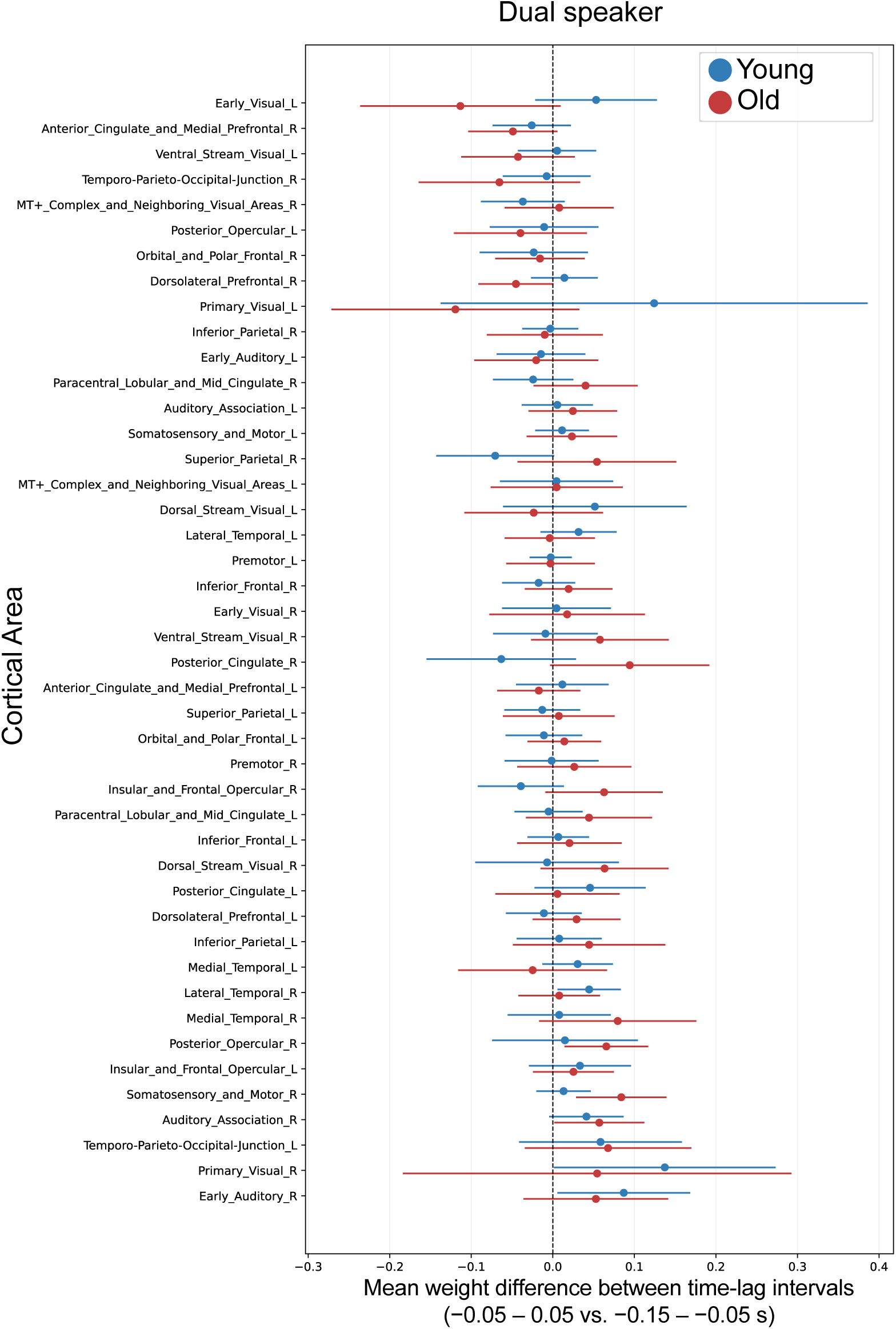
Tests on ocular volume conduction artifacts in brain activity per cortical area within dual speaker trials. Dots represent the mean weight difference between time lag the interval of -50 to 50ms and -150 to -50ms per age group and cortical area. Lines represent the 95% confidence interval. None of the cortical regions had a p-value smaller than .05 after fdr-correction across age groups.

**Figure S6:**
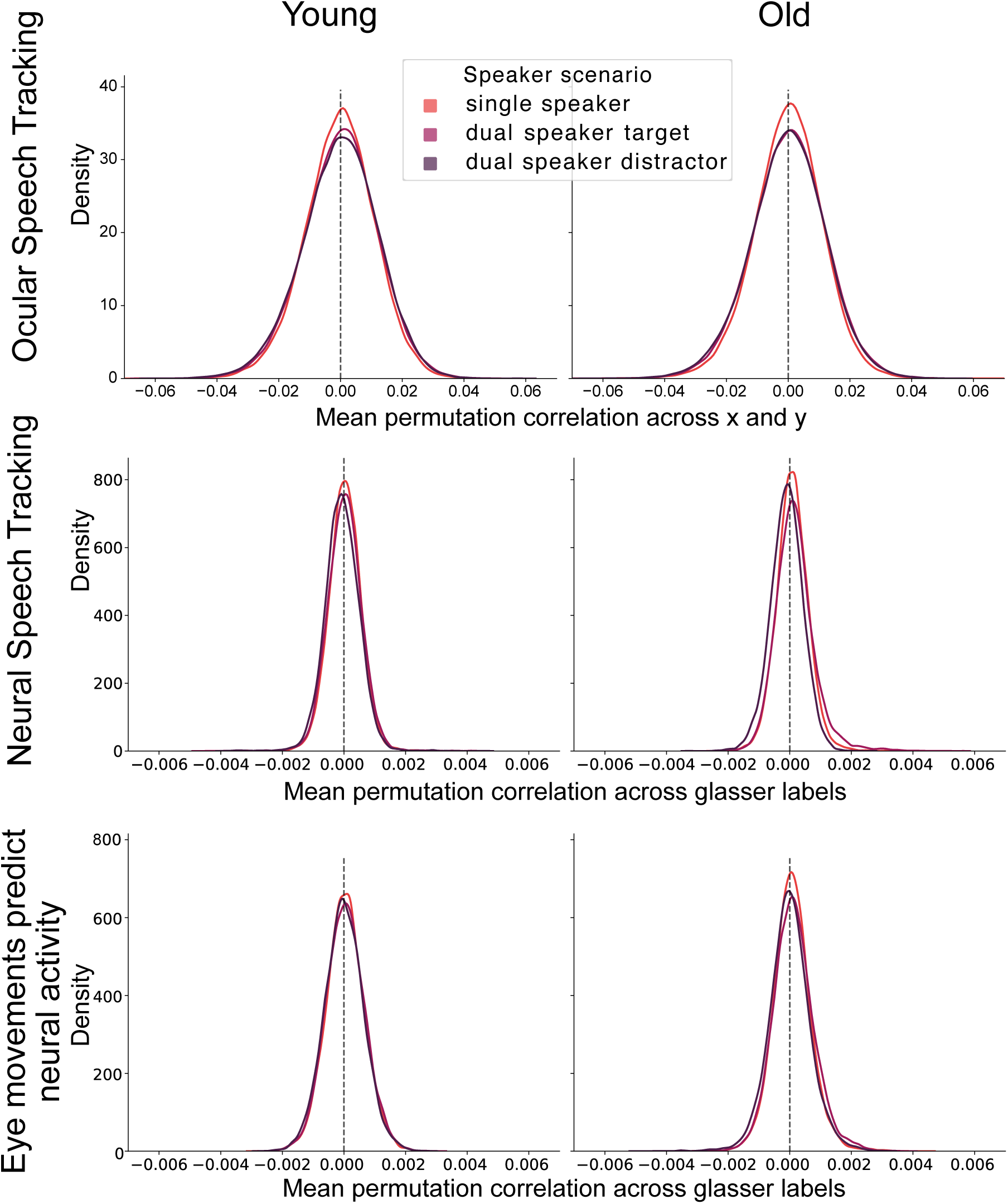
Kernel density estimations of permuted null distributions of TRF prediction accuracies by age group. Distributions were obtained by randomly pairing non-overlapping 10-second stimulus and response epochs across 1000 permutations for Ocular Speech Tracking and 200 permutations for analyses involving neural data. For visualization, distributions were averaged over vertical and horizontal directions of eye movements (upper panel) and over glasser labels (middle and lower panel). Separate null distributions were calculated for each participant and speaker scenario combination. The mean and standard deviation of the corresponding null distribution were used to z-standardize real TRF model prediction accuracies.

**Figure S7:**
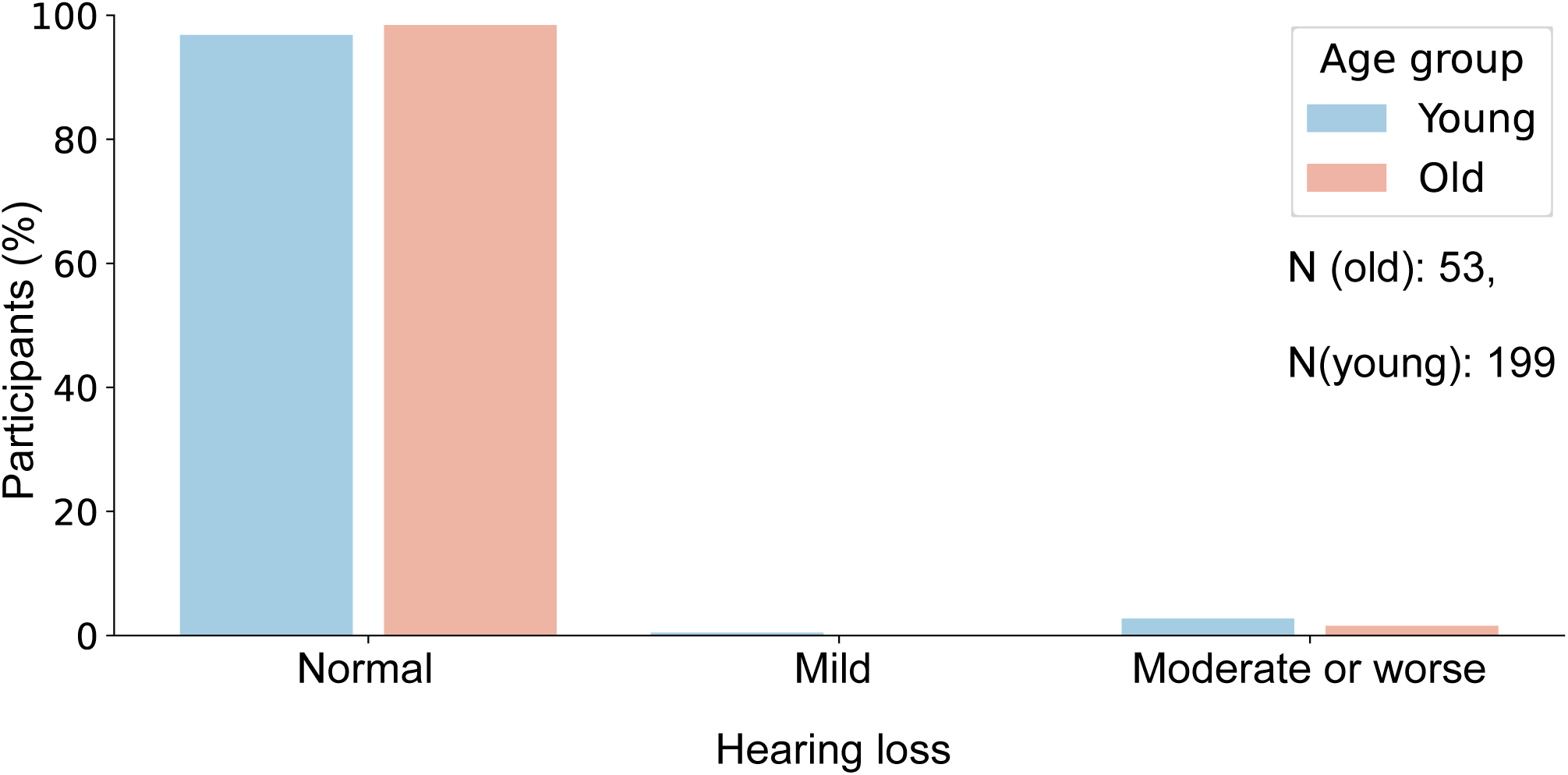
Percentage in hearing loss classifications across age groups. Hearing loss classification of older adults is based on available PTA data within the dataset of the present study. Data for hearing loss classification of younger adults are based on a large pool of unrelated assessments of PTA scores within our laboratory. There is no visible difference in percentages of participants within either of the categories, suggesting that our sample of older adults did not show higher percentage of mild, moderate or worse hearing loss.

### 10.2 Supplementary Tables

**Table S1:** Model summary statistics for Ocular Speech Tracking in relation to Speech Comprehension and Task Accuracy.

| (a) Pure Tone Audiometry |  |  |  |  |  |  |  |  |  |  |  |  |
|  |  | X |  |  | Y |  |  |  |  |  |  |  |
|  |  | *β* | 3% | 97% | *β* | 3% | 97% |  |  |  |  |  |
|---|---|---|---|---|---|---|---|---|---|---|---|---|
| PTA | Single speaker | 0.04 | -0.48 | 0.50 | -0.39 | -0.88 | 0.15 |  |  |  |  |  |
| Speaker Scenario | Distractor vs. single | -0.55 | -1.26 | 0.14 | -0.08 | -0.69 | 0.59 |  |  |  |  |  |
|  | Target vs. single | 0.38 | -0.30 | 1.09 | 0.39 | -0.23 | 1.06 |  |  |  |  |  |
| PTA × Speaker Scenario | Distractor vs. single | -0.09 | -0.77 | 0.60 | 0.12 | -0.50 | 0.81 |  |  |  |  |  |
|  | Target vs. single | -0.65 | -1.35 | 0.04 | -0.32 | -1.05 | 0.36 |  |  |  |  |  |
| (b) Speech Comprehension |  |  |  |  |  |  |  |  |  |  |  |  |
|  | Younger adults |  |  |  |  |  | Older adults |  |  |  |  |  |
|  | X |  |  | Y |  |  | X |  |  | Y |  |  |
|  | *β* | 3% | 97% | *β* | 3% | 97% | *β* | 3% | 97% | *β* | 3% | 97% |
| Ocular Speech Tracking | 0.02 | -0.10 | 0.15 | -0.12 | -0.24 | 0.00 | 0.04 | -0.08 | 0.15 | 0.01 | -0.13 | 0.13 |
| Speaker Scenario | -0.50* | -0.86 | -0.12 | -0.51* | -0.85 | -0.15 | -0.22 | -0.59 | 0.13 | -0.10 | -0.42 | 0.24 |
| Ocular Speech Tracking ×Speaker Scenario | 0.04 | -0.14 | 0.24 | 0.09 | -0.10 | 0.27 | 0.08 | -0.08 | 0.23 | -0.02 | -0.19 | 0.13 |
| (c) Effort |  |  |  |  |  |  |  |  |  |  |  |  |
|  | Younger adults |  |  |  |  |  | Older adults |  |  |  |  |  |
|  | X |  |  | Y |  |  | X |  |  | Y |  |  |
|  | *β* | 3% | 97% | *β* | 3% | 97% | *β* | 3% | 97% | *β* | 3% | 97% |
| Ocular Speech Tracking | 0.07 | -0.03 | 0.17 | -0.01 | -0.11 | 0.10 | -0.01 | -0.11 | 0.08 | -0.06 | -0.15 | 0.04 |
| Speaker Scenario | 0.86* | 0.60 | 1.13 | 0.89* | 0.64 | 1.17 | 0.56* | 0.30 | 0.82 | 0.61 | 0.38 | 0.85 |
| Ocular Speech Tracking ×Speaker Scenario | 0.02 | -0.12 | 0.18 | 0.05 | -0.11 | 0.21 | 0.04 | -0.07 | 0.17 | 0.00 | -0.11 | 0.13 |

*Note.* HDI = high density interval. PTA = Pure Tone Audiometry. All intervals represent 94% posterior HDIs. An effect is considered significant if the HDI does not overlap with zero.

**Table S2:** Significant temporal clusters for younger and older adults across speaker conditions.

| Younger adults |  | Older adults |  |
| Time interval (s) | *p*-value | Time interval (s) | *p*-value |
|---|---|---|---|
| Single vs. dual speaker target |  |  |  |
| 0.040–0.100 | 0.0002 | 0.050–0.090 | 0.0002 |
| 0.200–0.250 | 0.0028 | 0.120–0.150 | 0.0088 |
|  |  | 0.190–0.320 | 0.0002 |
| Dual speaker target vs. distractor |  |  |  |
| 0.060–0.170 | 0.0002 | 0.110–0.160 | 0.0008 |
| 0.550–0.590 | 0.0074 | 0.300–0.320 | 0.0048 |
| 0.640–0.680 | 0.0078 | 0.420–0.440 | 0.0326 |
| 0.700–0.720 | 0.0362 | 0.550–0.560 | 0.0136 |
| 0.740–0.800 | 0.0036 | 0.580–0.600 | 0.0036 |

**Table S3:** Model summary statistics for Oculo-Neural Coupling.

| (a) Speech Comprehension |  |  |  |  |  |  |  |  |  |
|  | Speaker scenario |  |  | Age group |  |  | Interaction |  |  |
|  | *β* | 3% | 97% | *β* | 3% | 97% | *β* | 3% | 97% |
|---|---|---|---|---|---|---|---|---|---|
| Oculo-Neural Coupling | 0.02 | -0.06 | 0.09 | -0.01 | -0.08 | 0.07 | -0.01 | -0.08 | 0.06 |
| Speaker Scenario | 0.20* | 0.07 | 0.33 | - | - | - | 0.20* | 0.08 | 0.33 |
| Age Group | - | - | - | -0.12 | -0.25 | 0.00 | -0.18* | -0.31 | -0.05 |
| Age Group x<br>Oculo-Neural Coupling | - | - | - | 0.05 | -0.12 | 0.20 | 0.03 | -0.11 | 0.18 |
| Age Group x<br>Speaker Scenario | - | - | - | - | - | - | -0.06 | -0.32 | 0.17 |
| Speaker Scenario x<br>Oculo-Neural Coupling | -0.02 | -0.02 | 0.13 | - | - | - | -0.04 | -0.18 | 0.09 |
| Age Group x<br>Speaker Scenario x<br>Oculo-Neural Coupling |  |  |  |  |  |  | -0.36* | -0.63 | -0.09 |
| (b) Effort |  |  |  |  |  |  |  |  |  |
|  | Speaker scenario |  |  | Age group |  |  | Interaction |  |  |
|  | *β* | 3% | 97% | *β* | 3% | 97% | *β* | 3% | 97% |
| Oculo-Neural Coupling | -0.04 | -0.17 | 0.10 | 0.13 | -0.03 | 0.29 | 0.03 | -0.10 | 0.16 |
| Speaker Scenario | -0.81* | -1.00 | -0.61 | - | - | - | -0.81* | -1.01 | -0.61 |
| Age Group | - | - | - | 0.26* | 0.07 | 0.58 | 0.38* | 0.07 | 0.69 |
| Age Group x<br>Oculo-Neural Coupling | - | - | - | -0.09 | -0.40 | 0.24 | -0.06 | -0.33 | 0.19 |
| Age Group x<br>Speaker Scenario | - | - | - | - | - | - | 0.21 | -0.19 | 0.60 |
| Speaker Scenario x<br>Oculo-Neural Coupling | 0.23 | 0.02 | 0.44 | - | - | - | 0.16 | -0.07 | 0.38 |
| Age Group x<br>Speaker Scenario x<br>Oculo-Neural Coupling |  |  |  |  |  |  | 0.33 | -0.11 | -0.76 |

*Note.* HDI = high density interval. All intervals represent 94% posterior HDIs. An effect is considered significant if the HDI does not overlap with the defined region of practical equivalence (-0.05 to 0.05).

**Table S4:**
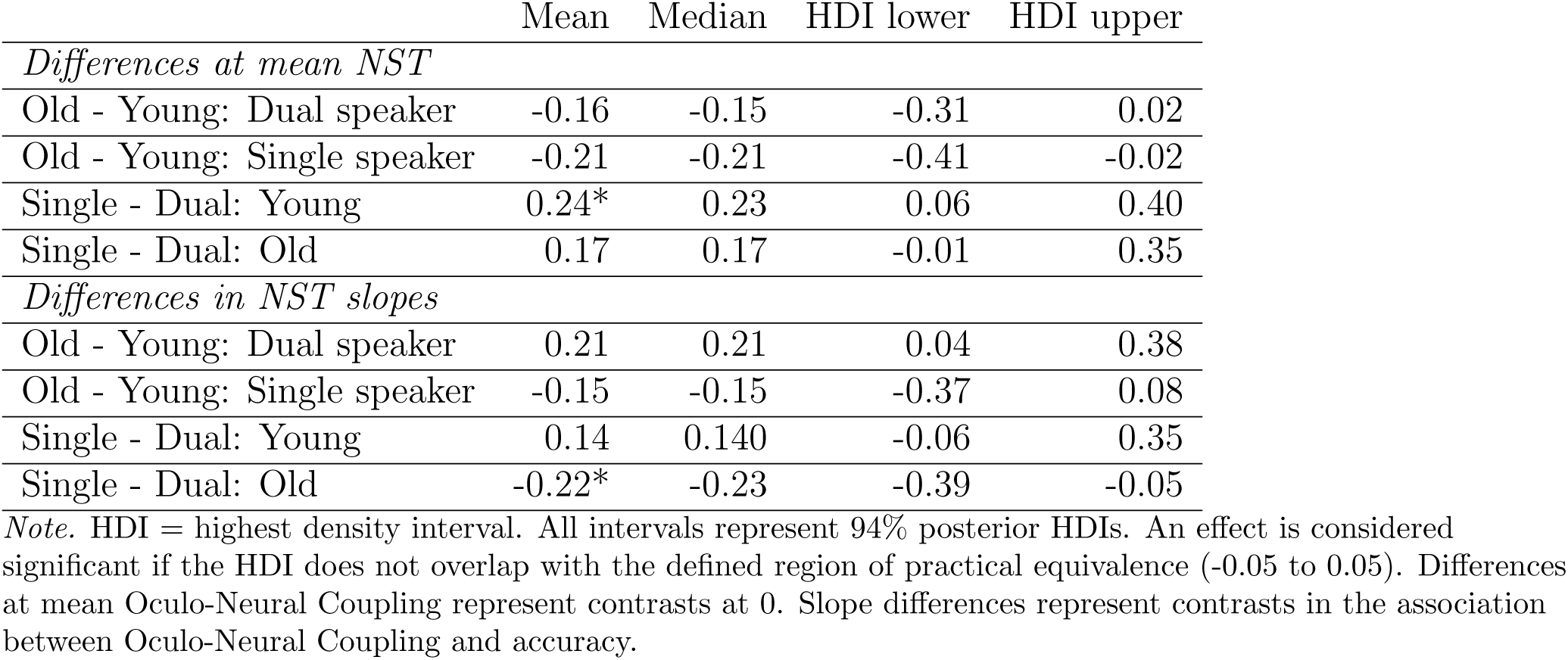
Posterior summaries of post-hoc comparisons for speech comprehension.

|  | Mean | Median | HDI lower | HDI upper |
|---|---|---|---|---|
| *Differences at mean NST* |  |  |  |  |
| Old - Young: Dual speaker | -0.16 | -0.15 | -0.31 | 0.02 |
| Old - Young: Single speaker | -0.21 | -0.21 | -0.41 | -0.02 |
| Single - Dual: Young | 0.24* | 0.23 | 0.06 | 0.40 |
| Single - Dual: Old | 0.17 | 0.17 | -0.01 | 0.35 |
| *Differences in NST slopes* |  |  |  |  |
| Old - Young: Dual speaker | 0.21 | 0.21 | 0.04 | 0.38 |
| Old - Young: Single speaker | -0.15 | -0.15 | -0.37 | 0.08 |
| Single - Dual: Young | 0.14 | 0.140 | -0.06 | 0.35 |
| Single - Dual: Old | -0.22* | -0.23 | -0.39 | -0.05 |

*Note.* HDI = highest density interval. All intervals represent 94% posterior HDIs. An effect is considered significant if the HDI does not overlap with the defined region of practical equivalence (-0.05 to 0.05). Differences at mean Oculo-Neural Coupling represent contrasts at 0. Slope differences represent contrasts in the association between Oculo-Neural Coupling and accuracy.

## References

Abril-Pla, O., Andreani, V., Carroll, C., Dong, L., Fonnesbeck, C. J., Kochurov, M., Kumar, R., Lao, J., Luhmann, C. C., Martin, O. A., Osthege, M., Vieira, R., Wiecki, T., & Zinkov, R. (2023). PyMC : A modern, and comprehensive probabilistic programming framework in Python. PeerJ Computer Science, 9 (e1516). 10.7717/peerj-cs.1516

Akalin-Acar, Z., & Gençer, N. G. (2004). An advanced boundary element method (BEM) implementation for the forward problem of electromagnetic source imaging. Physics in Medicine & Biology, 49 (21), 5011. 10.1088/0031-9155/49/21/012

An, H., Lee, J., Park, Y.-j., Suh, M.-W., & Lim, Y. (2025). Effects of Age on the Neural Tracking of Speech in Noise. Brain Sciences, 15 (8), 874. 10.3390/brainsci15080874

Arai, K., Keller, E. L., & Edelman, J. A. (1994). Two-dimensional neural network model of the primate saccadic system. Neural Networks, 7 (6), 1115–1135. 10.1016/S0893-6080(05)80162-5

Babkoff, H., & Fostick, L. (2017). Age-related changes in auditory processing and speech perception: Cross-sectional and longitudinal analyses. European Journal of Ageing, 14 (3), 269–281. 10.1007/s10433-017-0410-y

Benz, K. R., Hauswald, A., Suess, N., Gehmacher, Q., Demarchi, G., Schmidt, F., Herzog, G., Rösch, S., & Weisz, N. (2025). Eye Movements in Silent Visual Speech Track Unheard Acoustic Signals and Relate to Hearing Experience. eNeuro, 12 (4). 10.1523/ENEURO.0055-25.2025

Bergman, P., Glebe, D., & Wendin, K. M. E. (2021). Age-Related Decline in Senses and Cognition – A review. Senses and Sciences, 8 (2). Retrieved July 31, 2026, from https://sensesandsciences.com/index.php/Senses/article/view/215

Bialas, O., Dou, J., & Lalor, E. C. (2023). mTRFpy: A Python package for temporal response function analysis. Journal of Open Source Software, 8 (89), 5657. 10.21105/joss.05657

Bialas, O., & Lalor, E. C. (2025). Appropriate data segmentation improves speech encoding models: Analysis and simulation of electrophysiological recordings. PLOS One, 20 (5), e0323276. 10.1371/journal.pone.0323276

Bidelman, G. M., Villafuerte, J. W., Moreno, S., & Alain, C. (2014). Age-related changes in the subcortical–cortical encoding and categorical perception of speech. Neurobiology of Aging, 35 (11), 2526–2540. 10.1016/j.neurobiolaging.2014.05.006

Brainard, D. H. (1997). The Psychophysics Toolbox. Spatial Vision, 10 (4), 433–436. 10.1163/156856897X00357

Bronkhorst, A. W. (2015). The cocktail-party problem revisited: Early processing and selection of multi-talker speech. *Attention, Perception*, & Psychophysics, 77 (5), 1465–1487. 10.3758/s13414-015-0882-9

Brooks, C. J., Chan, Y. M., Anderson, A. J., & McKendrick, A. M. (2018). Audiovisual Temporal Perception in Aging: The Role of Multisensory Integration and Age-Related Sensory Loss. Frontiers in Human Neuroscience, 12, 192. 10.3389/fnhum.2018.00192

Correia, C., Lopez, K. J., Wroblewski, K. E., Huisingh-Scheetz, M., Kern, D. W., Chen, R. C., Schumm, L. P., Dale, W., McClintock, M. K., & Pinto, J. M. (2016). Global Sensory Impairment among Older Adults in the United States. Journal of the American Geriatrics Society, 64 (2), 306–313. 10.1111/jgs.13955

Crosse, M. J., Di Liberto, G. M., Bednar, A., & Lalor, E. C. (2016). The Multivariate Temporal Response Function (mTRF) Toolbox: A MATLAB Toolbox for Relating Neural Signals to Continuous Stimuli. Frontiers in Human Neuroscience, 10. 10.3389/fnhum.2016.00604

Crosse, M. J., Zuk, N. J., Di Liberto, G. M., Nidiffer, A. R., Molholm, S., & Lalor, E. C. (2021). Linear Modeling of Neurophysiological Responses to Speech and Other Continuous Stimuli: Methodological Considerations for Applied Research. Frontiers in Neuroscience, 15. 10.3389/fnins.2021.705621

De Benedictis, A., Duffau, H., Paradiso, B., Grandi, E., Balbi, S., Granieri, E., Colarusso, E., Chioffi, F., Marras, C. E., & Sarubbo, S. (2014). Anatomo-functional study of the temporoparieto-occipital region: Dissection, tractographic and brain mapping evidence from a neurosurgical perspective. Journal of Anatomy, 225 (2), 132–151. 10.1111/joa.12204

Decruy, L., Vanthornhout, J., & Francart, T. (2019). Evidence for enhanced neural tracking of the speech envelope underlying age-related speech-in-noise difficulties. Journal of Neurophysiology, 122 (2), 601–615. 10.1152/jn.00687.2018

Ding, N., Melloni, L., Zhang, H., Tian, X., & Poeppel, D. (2016). Cortical tracking of hierarchical linguistic structures in connected speech. Nature Neuroscience, 19 (1), 158–164. 10.1038/nn.4186

Ding, N., & Simon, J. Z. (2012). Neural coding of continuous speech in auditory cortex during monaural and dichotic listening. Journal of Neurophysiology, 107 (1), 78–89. 10.1152/jn.00297.2011

Doelling, K. B., Arnal, L. H., Ghitza, O., & Poeppel, D. (2014). Acoustic landmarks drive delta–theta oscillations to enable speech comprehension by facilitating perceptual parsing. NeuroImage, 85, 761–768. 10.1016/j.neuroimage.2013.06.035

Duncan, J., & Owen, A. M. (2000). Common regions of the human frontal lobe recruited by diverse cognitive demands. Trends in Neurosciences, 23 (10), 475–483. 10.1016/S0166-2236(00)01633-7

Ede, F. v. (2026). Looking into working memory through micro eye movements. Trends in Cognitive Sciences, 0 (0). 10.1016/j.tics.2026.06.001

Fischl, B. (2012). FreeSurfer. NeuroImage, 62 (2), 774–781. 10.1016/j.neuroimage.2012.01.021

Fleischmann, M., Van den Bossche, J., Jordahl, K., Richards, M. J., McBride, J., Wasserman, J., Ward, B., & Wolf, L. J. (2026). GeoPandas: Fundamental data structures for vector spatial data in Python. Computers, Environment and Urban Systems, 130, 102495. 10.1016/j.compenvurbsys.2026.102495

Frey, V., Langthaler, P., Raphaelis, E., Ring-Dimitriou, S., Kedenko, L., Aigner, E., Martinz, J., Gostner, I., Bathke, A., Sungler, P., Studnicka, M., Haschke-Becher, E., Trinka, E., Iglseder, B., & Paulweber, B. (2023). Frey Paracelsus 10,000 An Observational Cohort Study About the Health Status of the Population of Salzburg PPExMed 2023. Paracelsus Proceedings of Experimental Medicine, 2, 1–17. 10.33594/000000600

Füllgrabe, C., Moore, B. C. J., & Stone, M. A. (2015). Age-group differences in speech identification despite matched audiometrically normal hearing: Contributions from auditory temporal processing and cognition. Frontiers in Aging Neuroscience, 6. 10.3389/fnagi.2014.00347

Gaudrain, E., & Bașkent, D. (2018). Discrimination of Voice Pitch and Vocal-Tract Length in Cochlear Implant Users. Ear and Hearing, 39 (2), 226. 10.1097/AUD.0000000000000480

Gehmacher, Q., Schubert, J., Schmidt, F., Hartmann, T., Reisinger, P., Rösch, S., Schwarz, K., Popov, T., Chait, M., & Weisz, N. (2024). Eye movements track prioritized auditory features in selective attention to natural speech. Nature Communications, 15 (1), 3692. 10.1038/s41467-024-48126-2

Glasser, M. F., Coalson, T. S., Robinson, E. C., Hacker, C. D., Harwell, J., Yacoub, E., Ugurbil, K., Andersson, J., Beckmann, C. F., Jenkinson, M., Smith, S. M., & Van Essen, D. C. (2016). A multi-modal parcellation of human cerebral cortex. Nature, 536 (7615), 171–178. 10.1038/nature18933

Goossens, T., Vercammen, C., Wouters, J., & van Wieringen, A. (2017). Masked speech perception across the adult lifespan: Impact of age and hearing impairment. Hearing Research, 344, 109–124. 10.1016/j.heares.2016.11.004

Gramfort, A., Luessi, M., Larson, E., Engemann, D. A., Strohmeier, D., Brodbeck, C., Goj, R., Jas, M., Brooks, T., Parkkonen, L., & Hämäläinen, M. (2013). MEG and EEG data analysis with MNE-Python. Frontiers in Neuroscience, 7. 10.3389/fnins.2013.00267

Green, D. M. (1993). A maximum-likelihood method for estimating thresholds in a yes-no task. The Journal of the Acoustical Society of America, 93 (4 Pt 1), 2096–2105. 10.1121/1.406696

Hartmann, T., & Weisz, N. (2020). An Introduction to the Objective Psychophysics Toolbox. Frontiers in Psychology, 11. 10.3389/fpsyg.2020.585437

Hauswald, A., Keitel, A., Chen, Y.-P., Rösch, S., & Weisz, N. (2022). Degradation levels of continuous speech affect neural speech tracking and alpha power differently. European Journal of Neuroscience, 55 (11-12), 3288–3302. 10.1111/ejn.14912

Herrmann, B. (2023). The perception of artificial-intelligence (AI) based synthesized speech in younger and older adults. International Journal of Speech Technology, 26 (2), 395–415. 10.1007/s10772-023-10027-y

Herrmann, B. (2025). Age-related differences in the impact of background noise on neural speech tracking. Neurobiology of Aging, 153, 10–20. 10.1016/j.neurobiolaging.2025.06.001

Hickok, G., & Poeppel, D. (2007). The cortical organization of speech processing. Nature Reviews Neuroscience, 8 (5), 393–402. 10.1038/nrn2113

Holmqvist, K., Nyström, M., & Mulvey, F. (2012). Eye tracker data quality: What it is and how to measure it. Proceedings of the Symposium on Eye Tracking Research and Applications, 45–52. 10.1145/2168556.2168563

Holtze, B., Rosenkranz, M., Bleichner, M., Jaeger, M., & Debener, S. (2023). Eye-Blink Patterns Reflect Attention to Continuous Speech. Advances in Cognitive Psychology, 19, 177–200. 10.5709/acp-0387-6

Houck, J. M., & Claus, E. D. (2020). A comparison of automated and manual co-registration for magnetoencephalography. PLOS ONE, 15 (4), e0232100. 10.1371/journal.pone.0232100

Huang, H.-W., Meyer, A. M., & Federmeier, K. D. (2012). A “concrete view” of aging: Event related potentials reveal age-related changes in basic integrative processes in language. Neuropsychologia, 50 (1), 26–35. 10.1016/j.neuropsychologia.2011.10.018

Hunter, J. D. (2007). Matplotlib: A 2D graphics environment. Computing in Science & Engineering, 9 (3), 90–95. 10.1109/MCSE.2007.55

Huviyetli, M., & Chait, M. (2026). The Interplay of Bottom-Up Arousal and Attentional Capture during Auditory Scene Analysis: Evidence from Ocular Dynamics. Journal of Neuroscience, 46 (4). 10.1523/JNEUROSCI.0811-25.2025

Hyvarinen, A. (1999). Fast and robust fixed-point algorithms for independent component analysis. IEEE Transactions on Neural Networks, 10 (3), 626–634. 10.1109/72.761722

Jin, P., Zou, J., Zhou, T., & Ding, N. (2018). Eye activity tracks task-relevant structures during speech and auditory sequence perception. Nature Communications, 9 (1), 5374. 10.1038/s41467-018-07773-y

Karunathilake, I. M. D., Dunlap, J. L., Perera, J., Presacco, A., Decruy, L., Anderson, S., Kuchinsky, S. E., & Simon, J. Z. (2023). Effects of aging on cortical representations of continuous speech. Journal of Neurophysiology, 129 (6), 1359–1377. 10.1152/jn.00356.2022

Keitel, A., Gross, J., & Kayser, C. (2018). Perceptually relevant speech tracking in auditory and motor cortex reflects distinct linguistic features. PLoS Biology, 16 (3), e2004473. 10.1371/journal.pbio.2004473

Kuchinsky, S. E., & Vaden, K. I. (2020). Aging, Hearing Loss, and Listening Effort: Imaging Studies of the Aging Listener. In K. S. Helfer, E. L. Bartlett, A. N. Popper, & R. R. Fay (Eds.), Aging and Hearing: Causes and Consequences (pp. 231–256). Springer International Publishing. 10.1007/978-3-030-49367-7_10

LaCroix, A. N., & Ratiu, I. (2025). Saccades and Blinks Index Cognitive Demand during Auditory Noncanonical Sentence Comprehension. Journal of Cognitive Neuroscience, 37 (6), 1147– 1172. 10.1162/jocn_a_02295

Lalor, E. C., & Foxe, J. J. (2010). Neural responses to uninterrupted natural speech can be extracted with precise temporal resolution. European Journal of Neuroscience, 31 (1), 189–193. 10.1111/j.1460-9568.2009.07055.x

Leszczynski, M., Bickel, S., Nentwich, M., Russ, B. E., Parra, L., Lakatos, P., Mehta, A., & Schroeder, C. E. (2023). Saccadic modulation of neural excitability in auditory areas of the neocortex. Current Biology, 33 (7), 1185–1195.e6. 10.1016/j.cub.2023.02.018

Liberman, M. C. (1982). The cochlear frequency map for the cat: Labeling auditory-nerve fibers of known characteristic frequency. The Journal of the Acoustical Society of America, 72 (5), 1441–1449. 10.1121/1.388677

Liberman, M. C., Epstein, M. J., Cleveland, S. S., Wang, H., & Maison, S. F. (2016). Toward a Differential Diagnosis of Hidden Hearing Loss in Humans. PLOS ONE, 11 (9), e0162726. 10.1371/journal.pone.0162726

Liu, J., Stohl, J., & Overath, T. (2024). Hidden hearing loss: Fifteen years at a glance. Hearing Research, 443, 108967. 10.1016/j.heares.2024.108967

Liu, Y., Luo, C., Zheng, J., Liang, J., & Ding, N. (2022). Working memory asymmetrically modulates auditory and linguistic processing of speech. NeuroImage, 264, 119698. 10.1016/j.neuroimage.2022.119698

Ma, X., Monfared, R., Grant, R., & Goh, Y. M. (2024). Determining Cognitive Workload Using Physiological Measurements: Pupillometry and Heart-Rate Variability. Sensors, 24 (6), 2010. 10.3390/s24062010

Miller, E. K., & Cohen, J. D. (2001). An Integrative Theory of Prefrontal Cortex Function. Annual Review of Neuroscience, 24, 167–202. 10.1146/annurev.neuro.24.1.167

Moore, D. R., Edmondson-Jones, M., Dawes, P., Fortnum, H., McCormack, A., Pierzycki, R. H., & Munro, K. J. (2014). Relation between Speech-in-Noise Threshold, Hearing Loss and Cognition from 40–69 Years of Age. PLOS ONE, 9 (9), e107720. 10.1371/journal.pone.0107720

O’Connell, M. N., Barczak, A., McGinnis, T., Mackin, K., Mowery, T., Schroeder, C. E., & Lakatos, P. (2020). The Role of Motor and Environmental Visual Rhythms in Structuring Auditory Cortical Excitability. iScience, 23 (8). 10.1016/j.isci.2020.101374

Owen, A. M. (1997). The Functional Organization of Working Memory Processes Within Human Lateral Frontal Cortex: The Contribution of Functional Neuroimaging. European Journal of Neuroscience, 9 (7), 1329–1339. 10.1111/j.1460-9568.1997.tb01487.x

Park, D. C., & Reuter-Lorenz, P. (2009). The Adaptive Brain: Aging and Neurocognitive Scaffolding. Annual Review of Psychology, 60, 173–196. 10.1146/annurev.psych.59.103006.093656

Peelle, J. E., Troiani, V., Grossman, M., & Wingfield, A. (2011). Hearing Loss in Older Adults Affects Neural Systems Supporting Speech Comprehension. Journal of Neuroscience, 31 (35), 12638–12643. 10.1523/JNEUROSCI.2559-11.2011

Peelle, J. E., Troiani, V., Wingfield, A., & Grossman, M. (2010). Neural Processing during Older Adults’ Comprehension of Spoken Sentences: Age Differences in Resource Allocation and Connectivity. Cerebral Cortex, 20 (4), 773–782. 10.1093/cercor/bhp142

Peelle, J. E., & Wingfield, A. (2016). The Neural Consequences of Age-Related Hearing Loss. Trends in Neurosciences, 39 (7), 486–497. 10.1016/j.tins.2016.05.001

Petersen, E. B., Wöstmann, M., Obleser, J., & Lunner, T. (2017). Neural tracking of attended versus ignored speech is differentially affected by hearing loss. Journal of Neurophysiology, 117 (1), 18–27. 10.1152/jn.00527.2016

Pichora-Fuller, M. K., Kramer, S. E., Eckert, M. A., Edwards, B., Hornsby, B. W., Humes, L. E., Lemke, U., Lunner, T., Matthen, M., Mackersie, C. L., Naylor, G., Phillips, N. A., Richter, M., Rudner, M., Sommers, M. S., Tremblay, K. L., & Wingfield, A. (2016). Hearing Impairment and Cognitive Energy: The Framework for Understanding Effortful Listening (FUEL). Ear & Hearing, 37 (1), 5S–27S. 10.1097/AUD.0000000000000312

Presacco, A., Simon, J. Z., & Anderson, S. (2016a). Effect of informational content of noise on speech representation in the aging midbrain and cortex. Journal of Neurophysiology, 116 (5), 2356–2367. 10.1152/jn.00373.2016

Presacco, A., Simon, J. Z., & Anderson, S. (2016b). Evidence of degraded representation of speech in noise, in the aging midbrain and cortex. Journal of Neurophysiology, 116 (5), 2346–2355. 10.1152/jn.00372.2016

Ratelle, D., & Tremblay, P. (2025). Neural tracking of continuous speech in adverse acoustic conditions among healthy adults with normal hearing and hearing loss: A systematic review. Hearing Research, 466, 109367. 10.1016/j.heares.2025.109367

Reuter-Lorenz, P. A., & Park, D. C. (2014). How Does it STAC Up? Revisiting the Scaffolding Theory of Aging and Cognition. Neuropsychology Review, 24 (3), 355–370. 10.1007/s11065-014-9270-9

Rimmele, J. M., Zion Golumbic, E., Schröger, E., & Poeppel, D. (2015). The effects of selective attention and speech acoustics on neural speech-tracking in a multi-talker scene. Cortex, 68, 144–154. 10.1016/j.cortex.2014.12.014

Rimmele, J. M., Sussman, E., & Poeppel, D. (2015). The role of temporal structure in the investigation of sensory memory, auditory scene analysis, and speech perception: A healthy-aging perspective. International Journal of Psychophysiology, 95 (2), 175–183. 10.1016/j.ijpsycho.2014.06.010

Rizzuto, V., Kadosh, O., Montanari, R., & Bonneh, Y. S. (2026). Perceptual punctuation: Fixational eye movements reveal segmentation of auditory streams. Frontiers in Neuroscience, 20. 10.3389/fnins.2026.1731980

Rottach, K. G., Zivotofsky, A. Z., Das, V. E., Averbuch-heller, L., Discenna, A. O., Poonyathalang, A., & Leigh, R. J. (1996). Comparison of Horizontal, Vertical and Diagonal Smooth Pursuit Eye Movements in Normal Human Subjects. Vision Research, 36 (14), 2189–2195. 10.1016/0042-6989(95)00302-9

Schmidt, F., Chen, Y.-P., Keitel, A., Rösch, S., Hannemann, R., Serman, M., Hauswald, A., & Weisz, N. (2023). Neural speech tracking shifts from the syllabic to the modulation rate of speech as intelligibility decreases. Psychophysiology, 60 (11), e14362. 10.1111/psyp.14362

Schmidt, F., Demarchi, G., Müller-Voggel, N., Kia, S. M., Trinka, E., & Weisz, N. (2026, May). Accelerated neural aging as a systems-level vulnerability for tinnitus [ISSN: 2692-8205 Pages: 2026.05.13.724786 Section: New Results]. 10.64898/2026.05.13.724786

Schmidt, F., Weigl, A., Etzler, A., & Demarchi, G. (2026). AlmKanal. 10.5281/zenodo.23770931

Schmidt, F., Weisz, N., & Hartmann, T. (2025). PyRasa. 10.5281/zenodo.15323086

Schroeder, C. E., Wilson, D. A., Radman, T., Scharfman, H., & Lakatos, P. (2010). Dynamics of Active Sensing and perceptual selection. Current Opinion in Neurobiology, 20 (2), 172–176. 10.1016/j.conb.2010.02.010

Schubert, J., Gehmacher, Q., Schmidt, F., Hartmann, T., & Weisz, N. (2024). Prediction tendency, eye movements, and attention in a unified framework of neural speech tracking. bioRxiv, 2023.06.27.546746. 10.1101/2023.06.27.546746

Schubert, J., Gehmacher, Q., Schmidt, F., Hartmann, T., & Weisz, N. (2025). Prediction tendency, eye movements, and attention in a unified framework of neural speech tracking. eLife, 13. 10.7554/eLife.101262.2

Schubert, J., Gehmacher, Q., Schmidt, F., Hartmann, T., & Weisz, N. (2026). Prediction tendency, eye movements, and attention in a unified framework of neural speech tracking. eLife, 13. 10.7554/eLife.101262.3

Schubert, J., Schmidt, F., Gehmacher, Q., Bresgen, A., & Weisz, N. (2023). Cortical speech tracking is related to individual prediction tendencies. Cerebral Cortex, 33 (11), 6608–6619. 10.1093/cercor/bhac528

Schweinberger, S. R., Kawahara, H., Simpson, A. P., Skuk, V. G., & Zäske, R. (2014). Speaker perception. WIREs Cognitive Science, 5 (1), 15–25. 10.1002/wcs.1261

Shoenfelt, A., Isaacowitz, D. M., & Ebner, N. C. (2025). Eye Tracking in Aging: Challenges, Best Practices, and Novel Frontiers. ACM transactions on applied perception, 10.1145/3733834. https://doi.org/10.1145/3733834

Shukla, M., Nespor, M., & Mehler, J. (2007). An interaction between prosody and statistics in the segmentation of fluent speech. Cognitive Psychology, 54 (1), 1–32. 10.1016/j.cogpsych.2006.04.002

Slade, K., Plack, C. J., & Nuttall, H. E. (2020). The Effects of Age-Related Hearing Loss on the Brain and Cognitive Function. Trends in Neurosciences, 43 (10), 810–821. 10.1016/j.tins.2020.07.005

Smith, Z. M., Delgutte, B., & Oxenham, A. J. (2002). Chimaeric sounds reveal dichotomies in auditory perception. Nature, 416 (6876), 87–90. 10.1038/416087a

Strouse, A., Ashmead, D. H., Ohde, R. N., & Grantham, D. W. (1998). Temporal processing in the aging auditory system. The Journal of the Acoustical Society of America, 104 (4), 2385–2399. 10.1121/1.423748

Takahashi, M., & Shinoda, Y. (2018). Brain Stem Neural Circuits of Horizontal and Vertical Saccade Systems and their Frame of Reference. Neuroscience, 392, 281–328. 10.1016/j.neuroscience.2018.08.027

Taulu, S., & Simola, J. (2006). Spatiotemporal signal space separation method for rejecting nearby interference in MEG measurements. Physics in Medicine & Biology, 51 (7), 1759. 10.1088/0031-9155/51/7/008

Taulu, S., & Kajola, M. (2005). Presentation of electromagnetic multichannel data: The signal space separation method. Journal of Applied Physics, 97 (12), 124905. 10.1063/1.1935742

Teng, X., Cogan, G. B., & Poeppel, D. (2019). Speech fine structure contains critical temporal cues to support speech segmentation. NeuroImage, 202, 116152. 10.1016/j.neuroimage.2019.116152

Theeuwes, J., Belopolsky, A., & Olivers, C. N. L. (2009). Interactions between working memory, attention and eye movements. Acta Psychologica, 132 (2), 106–114. 10.1016/j.actpsy.2009.01.005

Van Veen, B., Van Drongelen, W., Yuchtman, M., & Suzuki, A. (1997). Localization of brain electrical activity via linearly constrained minimum variance spatial filtering. IEEE Transactions on Biomedical Engineering, 44 (9), 867–880. 10.1109/10.623056

Vanthornhout, J., Decruy, L., & Francart, T. (2019). Effect of Task and Attention on Neural Tracking of Speech. Frontiers in Neuroscience, 13. 10.3389/fnins.2019.00977

Vehtari, A., Gelman, A., Simpson, D., Carpenter, B., & Bürkner, P.-C. (2021). Rank-Normalization, Folding, and Localization: An Improved R^ for Assessing Convergence of MCMC (with Discussion). Bayesian Analysis, 16 (2), 667–718. 10.1214/20-BA1221

Visualization of Brain Statistics With R Packages ggseg and ggseg3d. (n.d.). 10.1177/2515245920928009

Waskom, M. L. (2021). Seaborn: Statistical data visualization. Journal of Open Source Software, 6 (60), 3021. 10.21105/joss.03021

Wen, H., & Liu, Z. (2016). Separating Fractal and Oscillatory Components in the Power Spectrum of Neurophysiological Signal. Brain Topography, 29 (1), 13–26. 10.1007/s10548-015-0448-0

Westner, B. U., Dalal, S. S., Gramfort, A., Litvak, V., Mosher, J. C., Oostenveld, R., & Schoffelen, J.-M. (2022). A unified view on beamformers for M/EEG source reconstruction. NeuroImage, 246, 118789. 10.1016/j.neuroimage.2021.118789

Wong, P. C. M., Jin, J. X., Gunasekera, G. M., Abel, R., Lee, E. R., & Dhar, S. (2009). Aging and cortical mechanisms of speech perception in noise. Neuropsychologia, 47 (3), 693–703. 10.1016/j.neuropsychologia.2008.11.032

Wu, P. Z., Liberman, L. D., Bennett, K., de Gruttola, V., O’Malley, J. T., & Liberman, M. C. (2019). Primary Neural Degeneration in the Human Cochlea: Evidence for Hidden Hearing Loss in the Aging Ear. Neuroscience, 407, 8–20. 10.1016/j.neuroscience.2018.07.053

Zan, P., Presacco, A., Anderson, S., & Simon, J. Z. (2020). Exaggerated cortical representation of speech in older listeners: Mutual information analysis. Journal of Neurophysiology, 124 (4), 1152–1164. 10.1152/jn.00002.2020

Zekveld, A. A., Heslenfeld, D. J., Johnsrude, I. S., Versfeld, N. J., & Kramer, S. E. (2014). The eye as a window to the listening brain: Neural correlates of pupil size as a measure of cognitive listening load. NeuroImage, 101, 76–86. 10.1016/j.neuroimage.2014.06.069

